# Mitochondria support resident cardiac macrophage homeostasis and modulate susceptibility to doxorubicin injury

**DOI:** 10.64898/2026.12.11.773451

**Authors:** Elena Moya-Ruiz, Miguel Galán, Vanessa Núñez, Sarai Martínez-Cano, Pablo Rodríguez-Silvestre, Diego Mañanes, Iván Fernández-López, Jon Sicilia, Sara Pascual, Pau Figuera-Belmonte, Lucas Orihuela Martínez-Costa, Alex Alcaide-Aldeano, Stefanie K Wculek, Iñaki Robles-Vera, David Sancho

## Abstract

Anthracyclines can cause clinically relevant cardiac injury, yet the contribution and metabolic requirements of resident cardiac macrophages remain incompletely defined. Here, we investigated the impact of oxidative phosphorylation (OXPHOS) metabolism in cardiac macrophages using a mouse model of mitochondrial transcription factor A (*Tfam*) deletion in the *Cx3cr1* lineage. *Tfam* deletion reduced mitochondrial DNA and altered metabolic dependency and efferocytosis in macrophages. In the heart, molecular changes in CCR2^-^ TIMD4^+^ resident cardiac macrophages, including loss of identity-associated genes, lipid accumulation, increased Annexin V staining, and reduced Ki67 expression, preceded their progressive postnatal decline. Cx3cr1^Cre^ *Tfam^f/f^* mice showed greater myocardial injury, fibrosis, impaired stroke volume and cardiac output, and reduced survival during doxorubicin treatment. Systemic depletion of CD169-positive macrophages produced a concordant increase in susceptibility. Resident-like cardiac macrophages expressed *Igf1*, and the induction of cardiac IGF-1 following doxorubicin administration was attenuated in Cx3cr1^Cre^ *Tfam^f/f^* mice. These findings identify IGF-1 as a candidate macrophage-associated reparative pathway. Consistent with this possibility, systemic recombinant IGF-1 reduced selected manifestations of DOX toxicity and partially compensated for the phenotype associated with Cx3cr1-lineage *Tfam* deficiency. These findings establish that TFAM-dependent mitochondrial integrity supports the identity and persistence of resident cardiac macrophages and associate macrophage perturbation with increased cardiac and organism-level vulnerability to DOX. They further identify cardiac macrophages as a potential therapeutic target to prevent chemotherapy-induced heart injury and IGF-1 as a candidate macrophage-associated reparative pathway.

## INTRODUCTION

Doxorubicin (DOX) is an anthracycline widely used to treat breast cancer, sarcomas, and hematological malignancies ^1^. Its antitumor activity involves DNA intercalating and inhibition of topoisomerase II, which disrupt mitochondrial function and enhance the generation of free radicals and oxidative stress ^2^. However, these effects are not restricted to cancer cells, and DOX can also damage healthy tissues, including the brain ^3,4^, liver ^5^, kidney ^6,7^, and heart.

Cardiac injury caused by anthracyclines, commonly termed anthracycline-induced cardiotoxicity (AIC), can lead to progressive ventricular dysfunction and heart failure, which is the leading cause of non-cancer-related mortality in these patients ^8,9^. Proposed mechanisms underlying AIC include cardiomyocyte death and atrophy ^10^, mitochondrial dysfunction ^11^, oxidative stress ^12^, calcium dysregulation ^13^, senescence ^14^ and maladaptive inflammatory responses^15^. Despite substantial progress in understanding these processes, therapeutic options preventing or reversing AIC remain limited. Modulation of the immune response has therefore emerged for reducing cardiac injury while preserving the antitumor activity of anthracyclines.

Both ischemic and nonischemic cardiac injury induce an inflammatory response that contributes to the clearance of damaged cells, tissue remodeling, and repair. However, excessive or unresolved inflammation can amplify myocardial injury and fibrosis. Several immune populations have been implicated in AIC, including CD8⁺ T cells ^16^, neutrophils ^17,18^ and invariant natural killer T cells ^19^. Although previous studies have established the involvement of resident cardiac macrophages in doxorubicin-induced cardiotoxicity^20–22^, the metabolic mechanisms that sustain their cardioprotective functions remain incompletely understood.

Macrophages constitute a major immune population in the heart and comprise ontogenically and functionally distinct subsets. Cardiac macrophages are frequently classified according to the expression of the chemokine receptor CCR2. CCR2⁺ macrophages are continuously replenished, at least in part, by circulating monocytes, whereas many CCR2⁻ resident cardiac macrophages originate during embryonic or early postnatal development and are maintained locally under steady-state conditions ^23–25^. Within the CCR2⁻ compartment, TIMD4 (phosphatidylserine receptor T-cell immunoglobulin and mucin domain containing 4) expression identifies a long-lived resident population with homeostatic and reparative properties, while additional resident-like subsets can be distinguished by expression of MHC class II and other markers ^26–28^.

Resident cardiac macrophages occupy specialized anatomical niches and participate in several aspects of cardiac development and homeostasis. Macrophages located near blood vessels support vascular development ^23^, and tissue remodeling ^29^, whereas populations associated with the cardiac conduction system facilitate electrical propagation ^30^.

During injury, resident macrophages contribute to the clearance of dead and damaged cells ^31,32^, regulation of inflammatory cell recruitment ^33,34^, neovascularization ^24^, extracellular-matrix remodeling ^35^ and resolution of inflammation ^31,36^. Their protective functions have been demonstrated in several cardiovascular diseases, such as myocardial infarction ^37^, myocarditis ^38^, and hypertension ^39^. Nevertheless, how resident cardiac macrophage identity and function are maintained metabolically, and whether these cells influence the response to anthracycline injury, remain incompletely defined.

Tissue-resident macrophages are long-lived cells whose transcriptional and functional identities are shaped by signals from their local environment. The emerging field of immunometabolism has revealed that these tissue-specific functions are closely linked to cellular metabolic state. Resident macrophage populations display metabolic heterogeneity in response to organ availability of oxygen, nutrients, lipids, and tissue-derived metabolites. Oxidative phosphorylation (OXPHOS) is a prominent metabolic feature of several resident macrophage populations and contributes to their differentiation, maintenance, and specialized functions ^40–42^. However, the mitochondrial requirements of resident cardiac macrophages have not been fully established.

Mitochondrial transcription factor A (TFAM) is required for mitochondrial DNA (mtDNA) maintenance and transcription. Loss of TFAM disrupts the expression of mitochondrially encoded respiratory-chain components and compromises mitochondrial integrity. Studies in other resident macrophage populations have shown that TFAM-dependent mitochondrial metabolism can regulate cellular maturation, lipid handling, stress responses, and long-term maintenance ^42–44^. These observations raise the possibility that resident cardiac macrophages are similarly dependent on mitochondrial integrity to preserve their identity and adapt to cardiac stress.

Metabolic disruption of resident cardiac macrophages could also compromise their communication with surrounding cardiac cells. These macrophages establish bidirectional communication with cardiomyocytes, endothelial cells, fibroblasts, and other stromal populations through direct contact ^30^, phagocytosis ^32^, extracellular vesicles ^45^, and soluble mediators ^39^. Such interactions allow macrophages to sense tissue damage and coordinate repair. Consequently, loss of macrophage identity or fitness associated to altered metabolism could impair the clearance of damaged cells, alter local inflammatory responses, and reduce the availability of reparative signals, thereby promoting persistent injury and pathological fibrosis.

Resident cardiac macrophages have been identified as an important local source of insulin-like growth factor 1 (IGF-1) ^39^. IGF-1 is a pleiotropic growth factor with established functions in cardiac development, cardiomyocyte survival and growth, vascular homeostasis, angiogenesis and tissue repair ^46^. Its effects may be mediated through direct action on cardiomyocytes ^39^, endothelial cells ^47^, fibroblasts ^48^, smooth muscle cells ^49^, and immune populations ^50^. However, whether an IGF-1-associated macrophage response contributes to protection during anthracycline exposure remains unknown.

This study investigated how TFAM-dependent mitochondrial integrity shapes resident cardiac macrophage identity and persistence, and whether mitochondrial perturbation of macrophages is associated with increased cardiac and organism-level susceptibility to DOX. We further examined IGF-1 as a candidate macrophage-associated reparative molecule and tested whether systemic recombinant IGF-1 administration could mitigate selected features of DOX toxicity.

## METHODS

### Mice

Mouse colonies were bred at the CNIC under specific pathogen-free conditions and on C57BL/6 background. *Tfam*^flox/flox^ ^51^ and *Cd169*^DTR^ ^52^ mice were kindly provided by Nils-Göran Larsson (Max Planck Institute for Biology of Ageing, Cologne, Germany) and Toshihiko Shiroshi (Riken BioResource Centre, Koyadai, Tsukubai, Ibaraki Japan), respectively. To target tissue-macrophages, Cx3cr1^Cre^ ^53^ were crossed with *Tfam*^flox/flox^ mice. Macrophage’s depletion was performed by intraperitoneal injection of 10 µg/Kg diphtheria toxin (DT; Sigma) three times per week (saline was used as control). Hsd:ICR (CD-1®) were used (Inotiv, Inc.) were also used as wild type mice in some of the experiments as a standard model for AIC, where indicated in the results.

Mice were group-housed, have not been used in previous procedures and were fed standard chow. Littermates of the same sex were randomly assigned to experimental groups. Male mice were used in experiments. Mice with the following ages were used for all experiments (as indicated) 3, 5 or 7 weeks (adult). The local ethics committee approved all animal studies. Animal studies were approved by the local ethics committee at CNIC, UAM and Comunidad de Madrid, PROEX 189.2/22. All animal procedures conformed to EU Directive 86/609/EEC and Recommendation 2007/526/EC regarding the protection of animals used for experimental and other scientific purposes, enforced in Spanish law under Real Decreto 1201/2005.

### Flow cytometry analysis and sorting

Hearts were harvested in cold PBS and digested using a mix of 0.25 mg/ml of Liberase^TM^ TL Research Grade (Sigma-Aldrich, 5401020001) and 50 mg/ml DNAse I (Biomatik, A4193) at 37°C for 30 minutes. Digested organs were then filtered through a 40μm cell strainer in cold FACS Buffer (PBS, 2.5% fetal bovine serum (FBS), 2 mM EDTA). Red blood cell lysis (Sigma-Aldrich, R7757) was performed for 5 minutes at room temperature and cells were resuspended in FACS Buffer.

Blood was collected from the submandibular vein or heart into heparin-coated tubes. A 100 µL aliquot of blood was lysed with 4 mL of red blood cell lysis buffer (Sigma-Aldrich) for 10 minutes at room temperature. After lysis, cells were washed and resuspended in FACS buffer for downstream analysis.

Single-cell suspensions were stained for 20 min at 4°C in FACS buffer with CD16/32 antibody (Tonbo Biosciences, 70-0161, 2.4G2) and a mix of fluorochrome-conjugated antibodies (summarized in Table 1): CCR2 (PE, R&D Systems, FAB5538P-100, 475301), CD11b (APC Fire, BioLegend, 101262, M1/70), CD11b (FITC, eBioscience™, 11-0112-85, M1/70), CD11c (Brilliant Violet 650, BioLegend, 117339, N418), CD127 (Brilliant Violet 421, BioLegend, 135023, A7R34), CD19 (APC, BD Biosciences, 550992, 1D3), CD19 (APC Fire, BioLegend, 115529, 6D5), CD3 (FITC, BioLegend, 100306, 145-2C11), CD3 (APC, BioLegend, 100235, 17A2), CD45 (APC, BioLegend, 103112, 30-F11), CD45 (eFluor™ 450, eBioscience™, 48-0451-82, 30-F11), CD45 (FITC, BioLegend, 103107, 30-F11), CD45 (PE, BioLegend, 103106, 30-F11), F4/80 (PE Cy7, eBioscience™, 25-4801-82, BM8), Ly6C (Brilliant Violet 605, BioLegend, 128035, HK1.4), Ly6C (Brilliant Violet 711, BioLegend, 128037, HK1.4), Ly6G (APC, BD Biosciences, 560599, 1A8), Ly6G (PE, BD Biosciences, 551461, 1A8), I-A/I-E (APC-eFluor 780, eBioscience, 47-5321-80, M5/114.15.2), I-A/I-E (FITC, BioLegend, 107605, M5/114.15.2), TIMD4 (PE Cy7, BioLegend, 130010, RMT4-54), XCR1 (PE, BioLegend, 148204, ZET).

**Table 1:** Antibodies and reagents used for flow cytometry.

| **Antibody/Reagent** | **Fluorophore** | **Clone** | **Company** | **Reference** |
|---|---|---|---|---|
| 4’,6-Diamidino-2-Phenylindole, Dihydrochloride (DAPI) |  |  | Thermo Fisher Scientific | D1306 |
| Anexin V | FITC |  | BioLegend | 640914 |
| CCR2 | PE | 475301 | R&D Systems | FAB5538P-100 |
| CD11b | APC Fire | M1/70 | BioLegend | 101262 |
| CD11b | FITC | M1/70 | eBioscience™ | 11-0112-85 |
| CD11c | Brilliant Violet 650 | N418 | BioLegend | 117339 |
| CD127 | Brilliant Violet 421 | A7R34 | BioLegend | 135023 |
| CD16/CD32 |  | 2.4G2 | Tonbo Biosciences | 70-0161 |
| CD19 | APC | 1D3 | BD Biosciences | 550992 |
| CD19 | APC Fire | 6D5 | BioLegend | 115529 |
| CD3 | APC | 17A2 | BioLegend | 100235 |
| CD3 | FITC | 145-2C11 | BioLegend | 100306 |
| CD45 | APC | 30-F11 | BioLegend | 103112 |
| CD45 | eFluor™ 450 | 30-F11 | eBioscience™ | 48-0451-82 |
| CD45 | FITC | 30-F11 | BioLegend | 103107 |
| CD45 | PE | 30-F11 | BioLegend | 103106 |
| F4/80 | PE Cy7 | BM8 | eBioscience™ | 25-4801-82 |
| I-A/I-E | APC-eFluor 780 | M5/114.15.2 | eBioscience | 47-5321-80 |
| I-A/I-E | FITC | M5/114.15.2 | BioLegend | 107605 |
| Ki67 | eFluor™ 660 | SolA15 | eBioscience™ | 50-5698-80 |
| Ly6C | Brilliant Violet 605 | HK1.4 | BioLegend | 128035 |
| Ly6C | Brilliant Violet 711 | HK1.4 | BioLegend | 128037 |
| Ly6G | APC | 1A8 | BD Biosciences | 560599 |
| Ly6G | PE | 1A8 | BD Biosciences | 551461 |
| Nile red staining |  |  | Sigma-Aldrich | N3013 |
| αPuromycin | AF647 | 12D10 | Sigma-Aldrich | MABE343-AF647 |
| TIMD4 | PE Cy7 | RMT4-54 | BioLegend | 130010 |
| ViaKrome 808 Fixable Viability Dye |  |  | Beckman Coulter Life Sciences | C36628 |
| XCR1 | PE | ZET | BioLegend | 148204 |

For viability staining, 4’,6-Diamidino-2-Phenylindole, Dihydrochloride (DAPI, Thermo Fisher Scientific, D1306) or ViaKrome 808 Fixable Viability Dye (Beckman Coulter Life Sciences, C36628) were used. For SCENITH assay, cells were fixed using Foxp3 / Transcription Factor Staining Buffer Kit (Tonbo Biosciences, TNB-1213-L150) and puromycin incorporation was determined by staining with an αPuromycin-AF647 antibody (Sigma-Aldrich, MABE343-AF647, 12D10) in Perm/Wash buffer for 45 min on ice. For proliferation and apoptosis assay, Ki67 (eFluor™ 660, eBioscience™, 50-5698-80, SolA15) and Annexin V (FITC, BioLegend, 640914) were respectively used following manufacturers’ instructions. For lipid content determination, Nile red staining (Sigma-Aldrich, N3013) was added at 1 μg/ml in PBS.

Leukocytes were identified as CD45⁺ cells. General cardiac macrophages were defined as CD45⁺ CD64⁺ cells. Within this population, tissue resident macrophages were gated as CD45⁺ CD64⁺ TIMD4⁺ CCR2⁻, whereas monocyte-derived cardiac macrophages were defined as CD45⁺ CD64⁺ TIMD4⁻ CCR2⁺. A third cardiac macrophage subset (CD45⁺ CD64⁺ TIMD4⁻ CCR2⁻) was also distinguished and considered as double negative population. Monocytes were characterized as CD45⁺ CD11b⁺ Ly6C⁺. Neutrophils were distinguished by the expression of CD45⁺ CD11b⁺ Ly6G⁺. Dendritic cells (DCs) were identified as CD45⁺ CD11c⁺ MHC-II⁺, and conventional dendritic cells type 1 (cDC1) were further distinguished by XCR1⁺ staining. B cells were recognized as CD45⁺ CD19⁺ lymphocytes, and T cells as CD45⁺ CD3^+^ lymphocytes. Large Peritoneal Macrophages (LPMs) were determined as F4/80^+^, CD11b^+^, CD115^+^.

For macrophage sorting, RNA-seq and scRNA-seq sample acquisition, CD45 MicroBeads UltraPure (Miltenyi Biotec, 130-052-301) were loaded into LS columns (Miltenyi Biotec, 130-042-401) and the positive fraction was collected according to manufacturers’ instructions before fluorescent staining. FACS sorting was performed using FACSAria™ Fusion Cell Sorter (Becton Dickinson).

Data acquisition was done using a FACSymphony (Becton Dickinson) or CytoFlex LX (Beckman Coulter) flow cytometry equipment and analyzed with FlowJo software version 10 (TreeStar).

### Mitochondrial and nuclear DNA quantification

Copy number of mtDNA measurement was performed as described ^54^. In brief, total DNA was extracted from LPMs or cardiac macrophages using QIAamp UCP DNA Micro Kit (Qiagen, 56204). Nuclear DNA (gnDNA) and mtDNA were quantified by *Sdh* and *Co2* (Table 2) transcripts levels, respectively, by quantitative PCR. mtDNA/nDNA quantification was calculated as ΔCt = Ct (gnDNA gene) – Ct (mtDNA gene); mtDNA/gnDNA = 2^(-ΔCt)^.

**Table 2:**
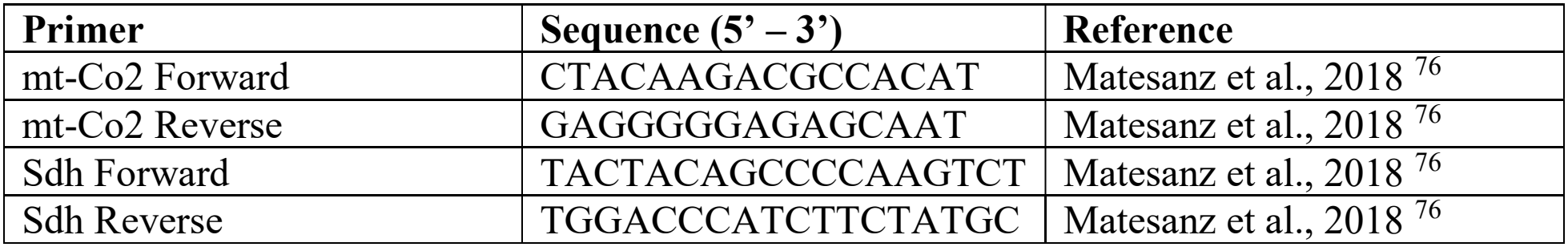
Overview of primers/oligonucleotides used for mtDNA/gnDNA quantification.

### Efferocytosis assay

Ex vivo efferocytosis assays were performed using Cell Trace CFSE (Invitrogen, C34554)-labelled Immortalized Mouse Embryonic Fibroblasts (MEFs). Apoptosis was induced by exposure cells to 40 mJ/cm2 (Stratolinker) in a small volume of PBS, followed by incubation in complete RPMI Medium 1640 (Gibco, 11875093) overnight. 1.5 x 10^5^ Large Peritoneal Macrophages (LPMs) per condition were plated prior to the addition of apoptotic cells. MEFs were incubated with macrophages at a ratio of 4:1 for 1 h. After incubation, macrophages were detached from the plates using 5 mM EDTA in PBS and subsequently stained for flow cytometry analysis. The percentage of MEFs^+^ macrophages and their respective Median Fluorescence Intensity (MFI) were quantified. Macrophages incubated at 4°C were used as controls.

### SCENITH

For the SCENITH assay, the procedure was performed following previously described methods ^55^. 10^5^ Large Peritoneal Macrophages (LPMs) per condition were seeded for 20 min and then treated for 15 min with DMSO (as control), 2-Deoxyglucose (100 mM), Oligomycin (0.1 μM) and Harringtonine (1 ug/mL), or a combination of these drugs. After incubation, puromycin (10 μg/mL, Thermo Fisher, A1113803) was added with the metabolic inhibitors for 30 min. Cells were washed and stained with primary conjugated antibodies against surface. Cells were then fixed and stained intracellularly for puromycin following Foxp3 / Transcription Factor Staining Buffer Kit (Tonbo Biosciences, TNB-1213-L150), and AF647-conjugated anti-puromycin monoclonal antibody for 1 h at 4 °C. After flow cytometry record, percentage of puromycin positive populations and MFI were analyzed to get dependence and capacity values. For analysis, puromycin low and high populations were determined based on control cells, and oligomycin and 2DG dependence were calculated as follows:

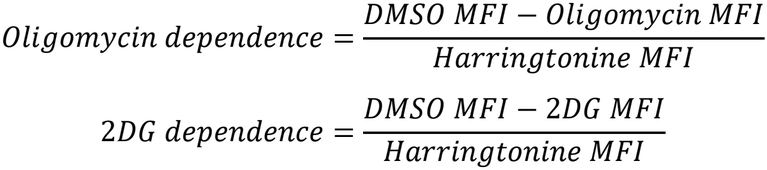

### Doxorubicin treatment

Adult mice (7 weeks old) received weekly intraperitoneal injections of DOX hydrochloride at 5mg/kg (2 mg/mL formulation; 999958.2, Meiji Pharma). Up to five doses were administered, for a maximum cumulative dose of 25 mg/kg; consequently, the cumulative dose received depended on the prespecified collection time point. Survival was monitored throughout the study. Animals assigned to intermediate analyses were euthanized 2 or 4 weeks after the first doxorubicin injection, and blood and heart samples were collected for analysis. In parallel, a separate cohort of mice was followed beyond the treatment period to assess survival.

Mice received subcutaneous injections of human IGF-1 (40 ng/g body weight; Miltenyi Biotec, 130-093-887) three times per week throughout the entire treatment period, starting on the same day as the first dose of DOX.

### Plasma analysis

Blood samples were obtained from heart and collected in heparin tubes. The plasma was collected after blood centrifugation at 5000 × g for 15 min and frozen at −80 °C. Serum biochemical parameters, such as creatine kinase MB (CK-MB), troponin I, alanine aminotransferase (ALT), aspartate aminotransferase (AST), and creatinine were analyzed with a Dimension RxL Max automated analyzer the day after the extraction.

### Echocardiography

Echocardiographic assessments were performed by an experienced operator blinded to experimental groups. Mice were evaluated before the first DOX injection and at either 2 or 6 weeks treatment initiation, as specified for each experiment. Imaging was conducted under isoflurane anesthesia using a high-frequency ultrasound system equipped with a 30-MHz linear probe (Vevo 2100, Vevo3100, or F2; Visualsonics Inc., Canada).

A base apex electrocardiogram was continuously monitored through 4 leads connected to the ultrasound machine and isoflurane delivery was adjusted to maintain the heart rate in 450 ± 50 bpm. Normothermia was maintained by placing mice in a heating platform. Images were recorded and transferred to a computer for posterior blinded analysis using the Vevo Workstation software. Echocardiographic images were acquired in standard parasternal long-axis views and subsequently analyzed in a blinded manner using Vevo Workstation software. Left ventricular systolic function was assessed by measuring left ventricular ejection fraction (LVEF), stroke volume (SV), and cardiac output (CO) from two-dimensional (B-mode) images.

### Histology

Paraffin-embedded hearts were cut into 5 µm sections with a Leica© Biosystems RM2245 Semi-Automated Rotary Microtome. Each section was positioned on a slide pre-heated to 42°C, incubated at 65°C for 30 min, and then rehydrated through 5 min incubations in xylene (mixture of isomers, ≥98.5%, AnalaR NORMAPUR® ACS, VWR Chemicals©), an ethanol series (100%, 96%, 70%, and 50%), and distilled H2O to use them in different special stainings.

For Picrosirius staining, the standard protocol was used, in which the samples were kept in Weigert’s hematoxilin for 1 minute, differentiated by several dips in 1% acid alcohol, stained in a 1% solution of sirius red (Direct red 80) in picric acid for one hour and then washed in a 0,5% solución of acetic acid. Then, deshidrated and mounted in DPX. Samples were digitalized with a scanner Axio Scan Z1® from Carl Zeiss S.A.

For image analysis the samples were digitalized with a scanner Axio Scan Z1® from Carl Zeiss S.A. Image analysis was performed using NDPview2 and ImageJ. Quantification of fibrosis, cardiomyocyte area was performed using an automatic macro.

### ELISA IGF-1

Hearts were flushed with PBS and flash frozen. Following tissue homogenization in PBS, samples underwent two freeze-thaw cycles and supernatant was collected after centrifugation (5000g for 5 min at 4 °C). Mouse anti-IGF-1 ELISA kit (R&D Biosystems) was used on the supernatants.

### Single cell RNA-sequencing (scRNA-seq)

For leukocyte enrichment, the pool of hearts was pre-purified using CD45 MicroBeads (Miltenyi Biotec; 130-042-401) for 20 minutes at 4°C. After washing, CD45⁺ cells were isolated using LS columns and the AutoMACS Separator (Miltenyi Biotec; 130-052-30), according to the manufacturer’s instructions. For sc RNA-seq in steady state comparing *Cx3cr1*^Cre^ *Tfam^f/f^* and control mice, CD45^+^ cells were isolated. For scRNAseq 2 weeks after the start of DOX treatment, CD45^+^, CD3^-^, CD19^-^, Ly6G^-^, CD11b^+^ cells were selected. In both cases, cells were sorted using FACSAria™ Fusion CellSorter (Becton Dickinson).

Then, cells were counted and their viability was checked using the Countess III cell counter (Thermofisher). Each cell suspension was loaded into one port of a Chromium Next GEM Chip G (10x Genomics). Single cells were encapsulated into emulsion droplets using the Chromium Controller (10x Genomics). Sequencing libraries were prepared using the Chromium Next GEM Single Cell 3’ Kit v3.1 (10x Genomics) following the manufacturer instructions. The average size of each library was then calculated using a High sensitivity DNA chip on a 2100 Bioanalyzer (Agilent Technologies) and the concentration was determined using the Qubit fluorometer (Thermofisher). Libraries were sequenced on two P2 flow cells of the NextSeq 2000 (Illumina) in paired-end configuration (28bp Read1, 10bp Index1, 10pb Index 2 and 90bp Read2). FastQ files for each sample were obtained using cellranger mkfastq pipeline (10x Genomics).

Single cell identification and transcriptome profile has been obtained using the 10X CellRanger pipeline (v8.0.1) ^56^ and mouse mm10 genome reference with ensemble gene build v98.

Single cells were filtered and clustered using Scater (v1.28.0) and Seurat (v4.40) ^57^ R packages. Cells were filtered using a sequencing depth between 800 and 30000, a minimum of 400 detected genes, a mitochondrial content below 10%, a gene expression complexity (percentage of reads from the top 50 genes) below 65% and a hemoglobin gene set expression below 1%. Doublets were identified using scDblFinder (v1.14.0) and were removed. MtDNA genes, hemoglobin subunits and genes present in less than 10 cells were excluded for downstream analysis. At the end of the filtering process, a total of 11154 cells were retained.

Resulting count matrix were normalized and scaled with standard parameters and using the most variable 2000 genes identified by variance-stabilizing transformation (VST). The samples were integrated using Harmony algorithm (v1.2.0) implemented in the Seurat package. After integration, cells were clustered by Seurat Louvain implementation algorithm with default settings on a neighbour graph built using 20 first principal components except PCs 2, 4, 12 and 13 which had a high enrichment in cell cycle genes to remove proliferative effect on clustering.

In the basal-stage scRNA-seq dataset comparing *Cx3cr1*^Cre^ *Tfam^f/f^* mice and control littermates, a small number of endothelial cells were identified. However, as all cells underwent a CD45-based sorting protocol prior to sequencing, these endothelial cells are likely contaminants and were therefore excluded from further analyses.

Cluster markers and differential expression analysis between conditions were obtained using Wilcox algorithm, testing only genes detected in more than 30% of cells for markers and 10% for differential expression on any cluster. Functional analysis was performed using enrichR (v3.2) and fgsea package (v1.26.9) to identify enriched pathways between conditions. Cell type annotation was performed manually based on the expression of characteristic marker genes for each cell population. Subclustering of macrophages were further analyzed by rescaling using the 1000 most variable genes and conducting principal component analysis (PCA) on the subset cells. For reclustering, the first 20 principal components were used with a cluster resolution of 0.2 (steady stage) and 0.5 (day 15 post DOX treatment) after integration with Harmony. scRNA-seq experiments were performed in the Genomics and Bioinformatic Unit of the CNIC.

Human single nucleus RNA-seq data were obtained from a previously published study. The dataset is publicly available on the Gene Expression Omnibus (GSE292067). Processed data were kindly provided by the corresponding author of the original study. No new sequencing experiments were performed in this study; all analyses are based on reprocessing of previously published data. Cells were clustered using the Seurat package based on SCT-normalized data with a clustering resolution of 0.8. Following cluster annotation, clusters containing very few cells and lacking a clearly defined transcriptional identity based on established marker genes were excluded from downstream analyses.

### Bulk RNA-Seq

Hearts from *Cx3cr1*^Cre^ *Tfam^f/f^* and control mice were processed and CD45^+^ cells were purified as protocol for scRNAseq previously descrived. CD45^+^, CD64^+^, CCR2^-^, TIMD4^+^ cells were sorted using FACSAria™ Fusion CellSorter (Becton Dickinson). RNA was extracted using RNeasy UCP Micro Kit (Qiagen, 73934). Bulk RNA-seq experiments were performed in the Genomics Unit of the CNIC. Libraries were prepared using the NEBNext Single Cell/Low Input RNA Library Prep Kit for Illumina (New England Biolabs) according to the manufacturer’s instructions. All libraries were sequenced in a Nextseq 2000 (Illumina). FastQ files for each sample were obtained using bcl2fastq v.2 2.20 software (Illumina). Reads were preprocessed using cutadapt to trim adapters and FastQC to assess read quality. Illumina adaptor sequences and adaptors from the low input NEBNext protocol were detected and removed and only reads longer than 30 bp were kept as valid. Resulting reads were mapped to the reference transcriptome GRCm38.102 using STAR ^58^ and gene expression levels were estimated using RSEM ^59^. Further analyses were performed in R (v.4.3.2). In brief, counts per million were calculated, and size factors for inter-sample normalization were determined using the trimmed mean of M values method. Then, data considering only genes with ≥8 counts filtered using edgeR ^60^ were used for differential expression analysis comparing *Cx3cr1*^Cre^ *Tfam^f/f^* vs. control *Tfam^f/f^* mice using the DESeq2 R package ^61^. Gene sets of specific pathways and functions were obtained from KEGG and the GO database using the limma and GO.db R packages. From these genes, only those significantly different (adj. p-value <= 0.05) were represented.

### Data availability

The data that support the findings of this study are available from the corresponding author upon reasonable request.

## RESULTS

### *Tfam* deficiency in the *Cx3cr1* linage alters macrophage metabolic dependency and efferocytosis

OXPHOS is a main metabolic feature of several tissue-resident macrophage populations in mice and humans. Because resident cardiac macrophages contribute to tissue homeostasis and repair, we investigated whether TFAM-dependent mitochondrial integrity is required for their identity and maintenance. To test this, we crossed *Tfam*^f/f^ mice with *Cx3cr1^Cre^* to generate *Cx3cr1*^Cre^ *Tfam^f/f^* mice, in which *Tfam* is deleted in Cx3cr1-expressing cells (Figure 1A).

**Figure 1.**
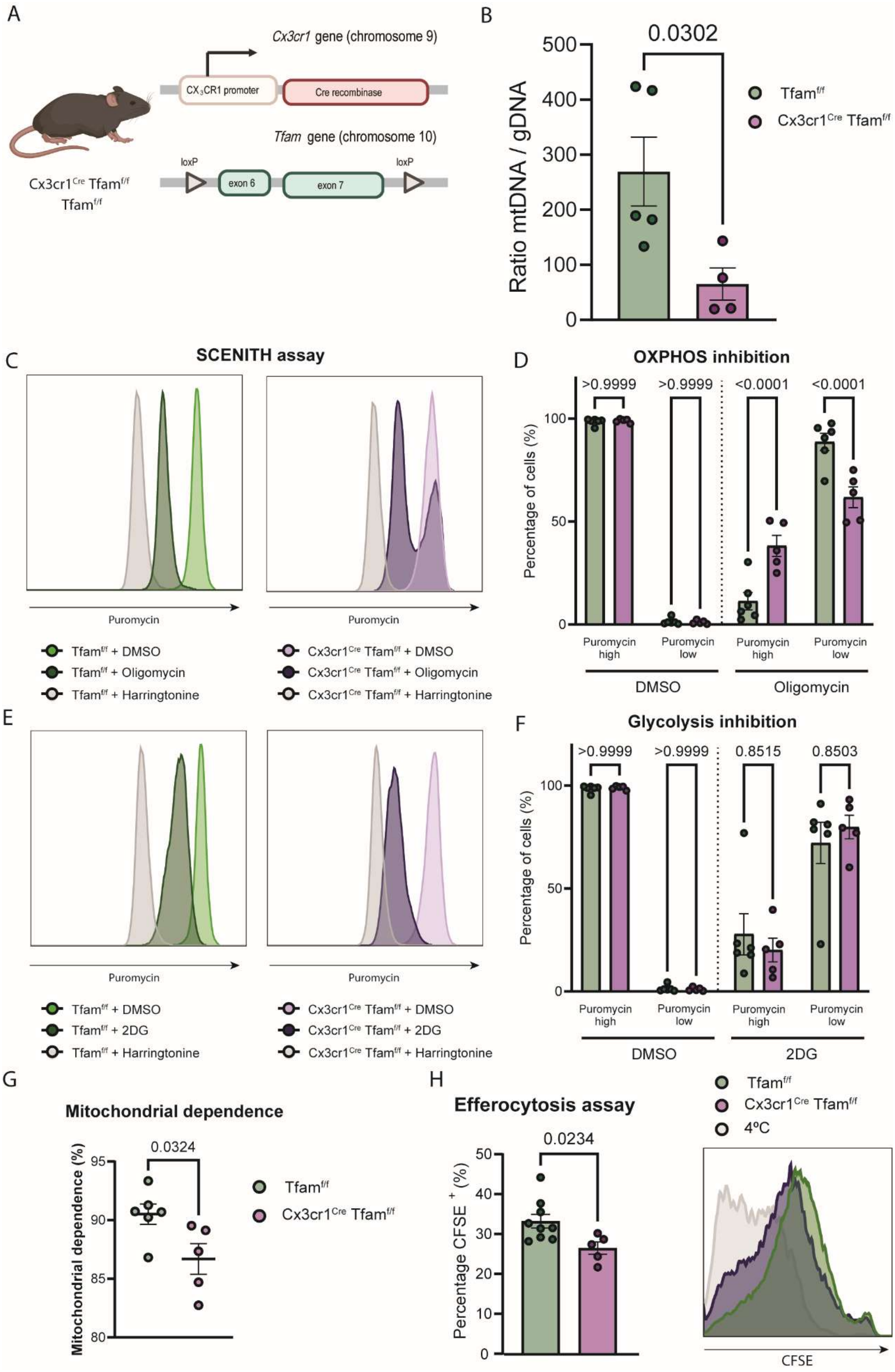
*Tfam* deficiency impairs oxidative phosphorylation and efferocytosis in Cx3cr1-lineage cells. **A**, Schematic representation of the generation of *Cx3cr1*^Cre^ *Tfam^f/f^* mice. **B**, Ratio of mitochondrial to nuclear DNA (mtDNA/nDNA), calculated as 2(-ΔCt), in sorted LPMs from *Cx3cr1*^Cre^ *Tfam^f/f^* mice and littermate controls (n = 4-5). **C**, Representative histograms of puromycin incorporation in control (**left**) and *Cx3cr1*^Cre^ *Tfam^f/f^* (**right**) treated with DMSO, oligomycin, or harringtonine, as assessed by SCENITH. **D**, Percentages of cells exhibiting high or low puromycin incorporation under basal conditions or following oligomycin-mediated inhibition of OXPHOS (n = 5-6). **E**, Representative histograms of puromycin incorporation in control (**left**) and *Cx3cr1*^Cre^ *Tfam^f/f^* LPMs (**right**) treated with DMSO, 2-deoxy-D-glucose (2-DG), or harringtonine, as assessed by SCENITH. **F**, Percentages of cells showing high or low puromycin incorporation under basal conditions or following 2-DG–mediated inhibition of glycolysis (n = 5-6). **G**, Mitochondrial dependence of LPMs from *Cx3cr1*^Cre^ *Tfam^f/f^* mice and littermate controls (n = 5-6). **H**, Percentage of CFSE^+^ LPMs following incubation with CFSE-labeled apoptotic cells, as assessed by flow cytometry (**left**; n=5–9), and representative histogram overlays from the efferocytosis assay showing *Cx3cr1*^Cre^ *Tfam^f/f^* LPMs, control LPMs, and the 4°C negative control (**right**). Data are presented as mean±SEM. Normality was assessed using the Shapiro–Wilk test. Comparisons in **B**, **G**, and **H** were performed using unpaired 2-tailed Student t tests. Data in **D** and **F** were analyzed by 2-way ANOVA. Exact *P* values are shown in the graphs.

We first validate that *Tfam* was effectively deleted in Cx3cr1-expressing macrophages. TFAM regulates mtDNA replication and transcription and is consequently required for the expression of multiple mitochondrially encoded complexes of the electron transport chain (ETC). Because constitutive *Cx3cr1-Cre* targets multiple tissue macrophage populations, including large peritoneal macrophages (LPMs), we first used this accessible population to assess the consequences of *Tfam* deletion. LPMs from *Cx3cr1*^Cre^ *Tfam^f/f^* showed a marked reduction in the mitochondrial-to-nuclear DNA ratio, confirming impaired mitochondrial genome maintenance upon *Tfam* deletion (Figure 1B).

We next used SCENITH, which estimates cellular metabolic dependency through changes in puromycin incorporation after pharmacological inhibition of mitochondrial or glycolytic metabolism (Supplementary Figure 1A). Following oligomycin treatment, a subpopulation of LPMs from *Cx3cr1*^Cre^ *Tfam^f/f^* mice maintained high puromycin incorporation. This response was not observed in control LPMs, in which oligomycin treatment resulted in decreased puromycin incorporation, as expected (Figure 1C-D and Supplementary Figure 1B-C). By contrast, inhibition of glycolysis with 2-deoxy-D-glucose resulted in a comparable decrease in protein translation in both genotypes (Figure 1E–F and Supplementary Figure 1D). SCENITH-derived calculations therefore indicated reduced mitochondrial dependency in *Tfam*-deficient LPMs (Figure 1G and Supplementary Figure 1E).

Because cellular metabolism supports specialized macrophage functions ^36,62,63^, we next examined efferocytosis using CFSE-labelled apoptotic immortalized mouse embryonic fibroblasts (MEFs). *Tfam*-deficient LPMs displayed reduced uptake of apoptotic cells compared with control macrophages (Figure 1H, Supplementary Figure 1F).

Together, these results demonstrate that *Tfam* deletion reduces mitochondrial genome maintenance, alters translation-based estimates of metabolic dependency, and is associated with impaired efferocytosis in LPMs. Because the functional assays in this initial analysis were performed in peritoneal rather than cardiac macrophages, their relevance to resident cardiac macrophage function was subsequently examined using cardiac phenotyping and transcriptional analyses.

### *Tfam* deficiency is associated with the progressive postnatal loss of resident cardiac macrophages

To determine how *Tfam* deletion affected cardiac immune populations, we performed single-cell RNA sequencing (scRNA-seq) of CD45⁺ cells isolated from the hearts of adult *Cx3cr1*^Cre^ *Tfam^f/f^* mice and control littermates under steady-state conditions. Unsupervised clustering identified the major cardiac leukocyte populations, including macrophages, monocytes, neutrophils, B cells, T cells, dendritic cells, NK cells, and type 2 innate lymphoid cells (ILC2) (Figure 2A). Cell populations were annotated according to the expression of canonical lineage markers (Figure 2B, Supplementary Figure 2A).

**Figure 2.**
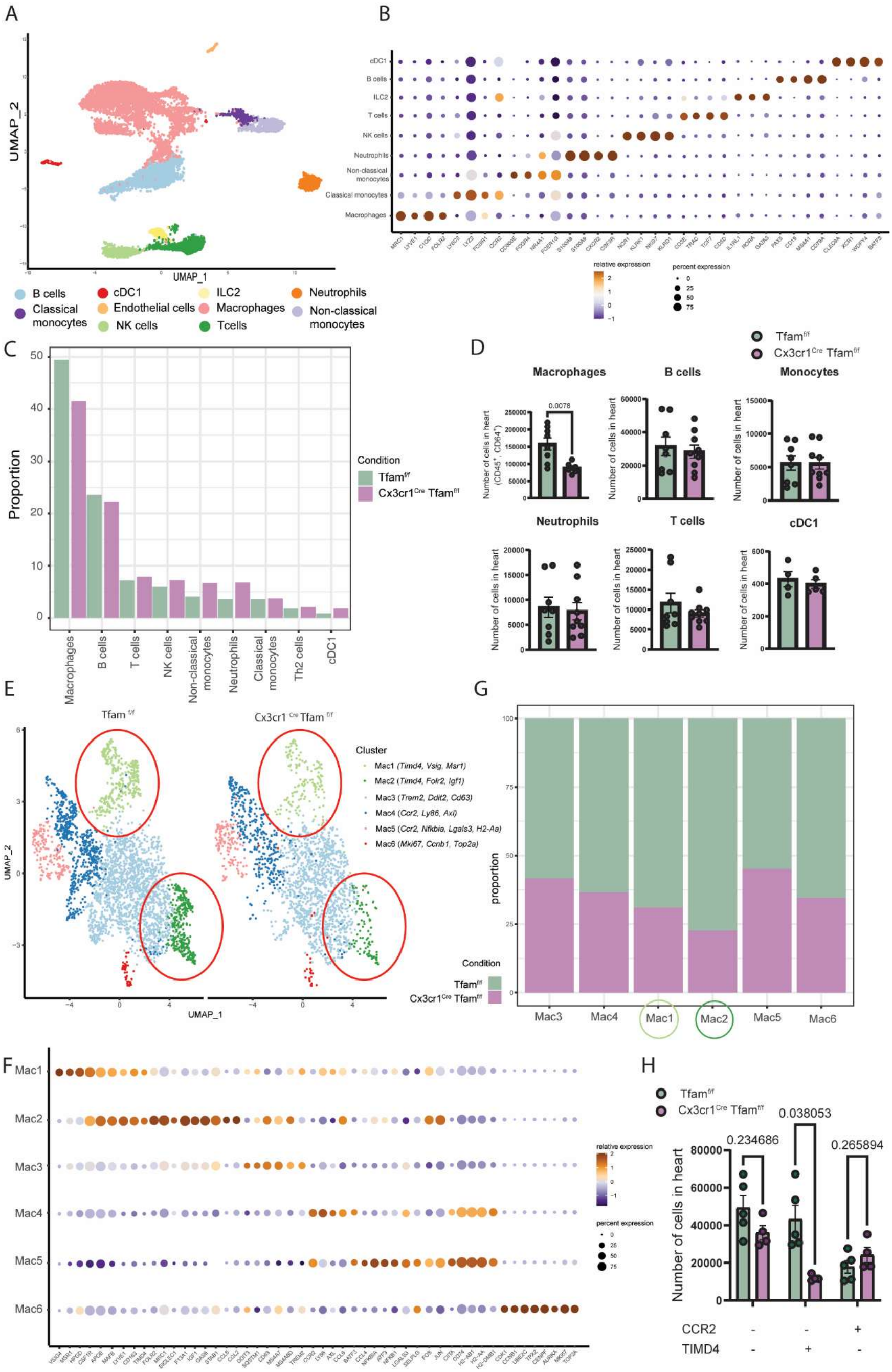
*Tfam* deficiency in *Cx3cr1*-lineage cells selectively reduces resident cardiac macrophages in adult mice. **A**, UMAP plot of scRNA-seq data from CD45⁺ cells sorted from adult hearts under steady state conditions, showing the identified immune cell populations. Data from *Cx3cr1*^Cre^ *Tfam^f/f^* mice and littermate controls were integrated for visualization (n = 3 pooled hearts per genotype). **B**, Dot plot showing the expression of representative marker genes across the identified cardiac immune cell populations. Dot size represents the percentage of cells expressing each gene, and color indicates relative expression. **C**, Relative abundance of the indicated immune cell populations in *Cx3cr1*^Cre^ *Tfam^f/f^* and control hearts in the scRNA-seq dataset. **D**, Flow cytometric quantification of the indicated immune cell subsets in adult hearts from *Cx3cr1*^Cre^ *Tfam^f/f^* mice and littermate controls (n = 4-9). **E**, UMAP visualization of macrophage subclusters from control **(left)** and *Cx3cr1*^Cre^ *Tfam^f/f^* hearts **(right).** The two CCR2⁻ TIMD4⁺ resident macrophage subclusters, Mac1 and Mac2, are highlighted. **F**, Dot plot showing the expression of representative marker genes used to define the cardiac macrophage subclusters. Dot size represents the percentage of cells expressing each gene, and color indicates relative expression. **G**, Relative abundance of the indicated macrophage subclusters in *Cx3cr1*Cre *Tfam^f/f^* and control hearts in the scRNA-seq dataset. **H**, Flow cytometric quantification of CCR2⁻ TIMD4⁻, CCR2⁻ TIMD4⁺ and CCR2⁺ TIMD4⁻ cardiac macrophage subsets in adult *Cx3cr1*Cre *Tfam^f/f^* mice and littermate controls. Data in **D** and **H** are presented as individual values and mean±SEM. Normality was assessed using the Shapiro–Wilk test. Comparisons in **D** were performed using unpaired 2-tailed Student t tests. Comparisons in **H** were performed using multiple unpaired 2-tailed t tests with Welch correction. Exact *P* values are shown in the graphs.

The single-cell dataset showed a lower relative abundance of macrophages in *Cx3cr1*^Cre^ *Tfam*^f/f^ hearts, whereas the relative representation of the other immune populations was maintained (Figure 2C). Because the single-cell samples comprised pooled hearts, we treated these compositional findings as descriptive and validated them independently by flow cytometry. This analysis confirmed a reduction in the absolute number of CD64^+^ cardiac macrophages in *Cx3cr1*^Cre^ *Tfam*^f/f^ hearts, without significant changes in the other cardiac leukocyte populations examined (Figure 2D, Supplementary Figure 2B-C).

Subclustering of cardiac macrophages identified six transcriptionally distinct populations (Figure 2E-G). Resident cardiac macrophages expressed *Timd4* together with genes associated with efferocytosis Mac1 (*Timd4, Cd163, Gas6*) and tissue repair Mac2 (*Timd4, Lyve1, Folr2, Igf1*). Mac3 expressed genes related to cellular stress and lipid handling (*Cd63, Ddit3, Sqstm1*). Mac4 and Mac5 expressed Ccr2, consistent with a monocyte-derived origin, with Mac5 additionally expressing activation-associated genes (*Nfkbia, Lgals3, H2-Aa*). Mac6 showed proliferation-associated genes (*Mki67, Ccnb1, Top2a*).

Flow cytometry analysis demonstrated that the reduction in cardiac macrophages primarily affected the CCR2⁻TIMD4⁺ resident compartment, whereas CCR2⁻TIMD4⁻ and CCR2⁺TIMD4⁻ macrophages were comparatively preserved (Figure 2H). The single-cell analysis similarly identified two distinct *Timd4*⁺ expressing resident macrophage that were both underrepresented in *Cx3cr1*^Cre^ Tfam^f/f^ hearts (Supplementary Figure 2D-E). The Mac1 subset, characterized by *Vsig4* expression, was enriched in genes associated with antigen presentation, lymphocyte interaction, and TGF-β signaling. In contrast, Mac2 subset expressed *Ccl8* and showed transcriptional programs related to tissue sensing, repair, angiogenesis and TNF signaling.

These findings show that, among the cardiac immune populations examined, constitutive *Tfam* deletion in the Cx3cr1 lineage is associated with a selective reduction in CCR2⁻TIMD4⁺ resident cardiac macrophages within the heart.

### Metabolic dysregulation in heart resident macrophages precedes age-dependent loss

To define the temporal development of the resident macrophage phenotype, we quantified CCR2⁻TIMD4⁺ cardiac macrophages at 3, 5, and 7 weeks of age. At 3 weeks, *Cx3cr1*Cre *Tfam^f/f^* and control littermates had comparable numbers of CCR2⁻TIMD4^+^ cardiac macrophages. A reduction became apparent from 5 weeks-old and was more pronounced in adult mice (Figure 3A). We therefore analyzed sorted CCR2⁻TIMD4⁺ cardiac macrophages from 3-week-old mice to identify molecular alterations preceding their numerical decline.

**Figure 3.**
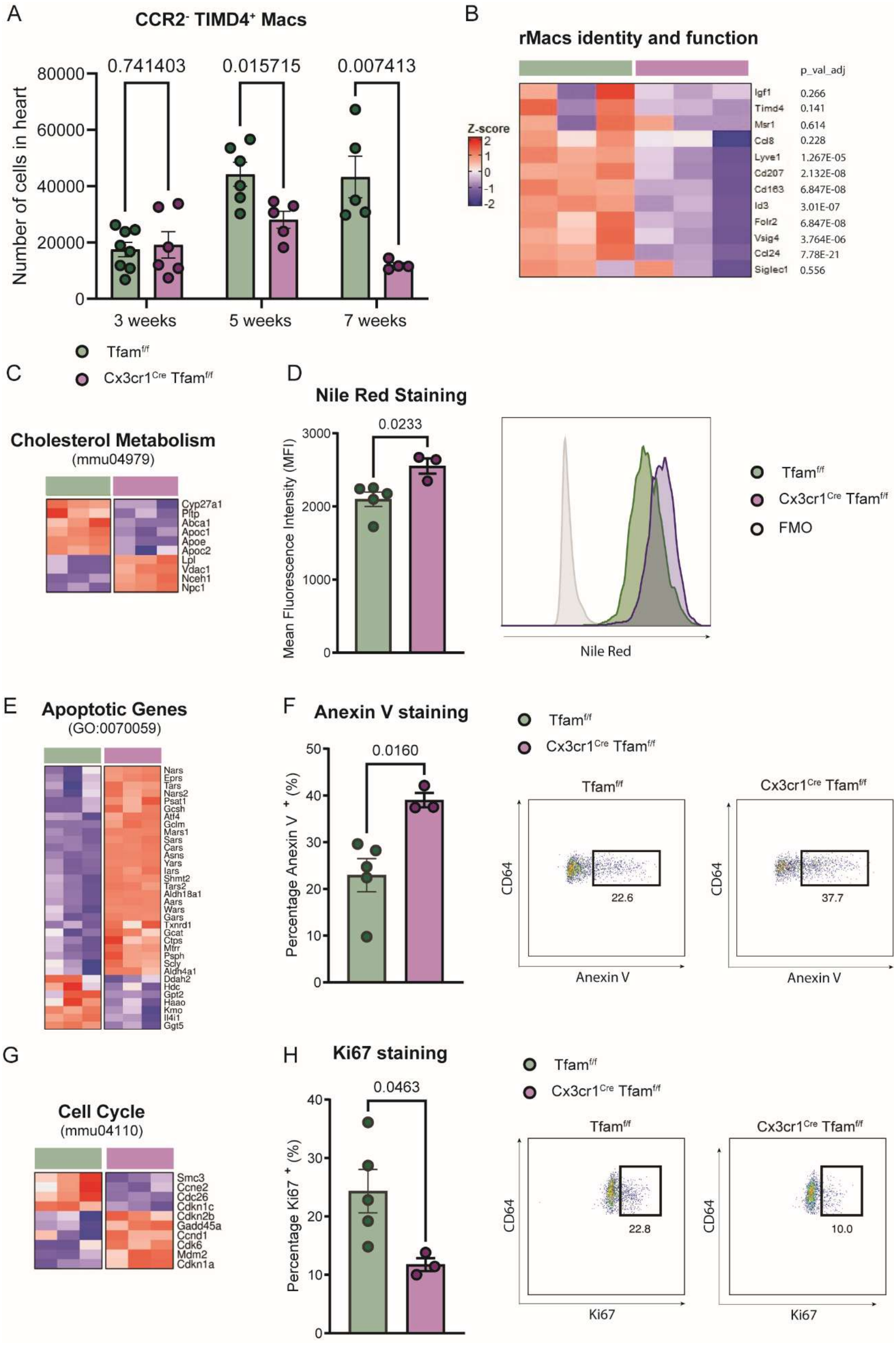
Molecular and cellular alterations precede the postnatal decline of resident cardiac macrophages in *Cx3cr1*Cre *Tfam^f/f^* mice. **A**, Absolute numbers of CCR2⁻TIMD4⁺ resident cardiac macrophages, defined as CD45⁺CD64⁺CCR2⁻TIMD4⁺ cells, in *Cx3cr1*Cre *Tfam^f/f^* mice and littermate *Tfam^f/f^* controls at 3, 5, and 7 weeks of age (n = 4-8 mice per group). **B** and **C**, Heatmaps showing the relative expression of selected genes associated with resident macrophage identity (B) and cholesterol metabolism (C) in sorted CCR2⁻TIMD4⁺ resident cardiac macrophages from 3-week-old *Cx3cr1*Cre *Tfam^f/f^* mice and littermate *Tfam^f/f^* controls. Columns represent biological samples and rows represent genes. Expression values are row-scaled Z scores. For each genotype, n=3 independent samples generated from 3 pooled hearts per sample. **D**, Neutral-lipid content in CCR2⁻TIMD4⁺ resident cardiac macrophages assessed by Nile Red staining. The graph shows the mean fluorescence intensity (MFI), and the histogram shows representative Nile Red fluorescence distributions and the fluorescence-minus-one control (FMO; n=3–5 mice per group). **E**, Heatmap showing the relative expression of selected genes associated with intrinsic apoptotic pathways in sorted CCR2⁻TIMD4⁺ resident cardiac macrophages. Columns represent biological samples and rows represent genes; expression values are row-scaled Z scores (n=3 independent pooled samples per genotype). **F**, Frequency of Annexin V⁺ cells among CCR2⁻TIMD4⁺ resident cardiac macrophages. The graph shows quantitative data, and the plots show representative flow-cytometric analyses (n=3–5 mice per group). **G**, Heatmap showing the relative expression of selected cell-cycle-associated genes in sorted CCR2⁻TIMD4⁺ resident cardiac macrophages. Columns represent biological samples and rows represent genes; expression values are row-scaled Z scores (n=3 independent pooled samples per genotype). **H**, Frequency of Ki67⁺ cells among CCR2⁻TIMD4⁺ resident cardiac macrophages. The graph shows quantitative data, and the plots show representative flow-cytometric analyses (n=3–5 mice per group). Data in **A**, **D**, **F**, and **H** are presented as individual biological replicates with mean±SEM. Statistical significance was assessed using multiple unpaired 2-tailed Student t tests in **A**, an unpaired 2-tailed Student t test in **D** and **H**, and a 2-tailed Mann–Whitney U test in **F**. Exact *P* values are shown in the figure. FMO indicates fluorescence minus one; MFI, mean fluorescence intensity.

Bulk RNA-seq analysis identified 615 upregulated and 896 downregulated genes in *Cx3cr1*Cre *Tfam^f/f^* macrophages relative to controls. These changes included reduced *Tfam* expression, which was in line with a lower mitochondrial-to-nuclear DNA ratio (Supplementary Figure 3A-C). *Tfam*-deficient cardiac macrophages also showed a downregulation of mitochondrial genes primarily involved in OXPHOS, concomitant with an upregulation of glycolytic pathways (Supplementary Figure 3D-E), indicative of a metabolic shift often associated with mitochondrial stress.

Several genes associated with resident macrophage identity, including *Timd4*, *Lyve1*, *Cd163*, *Folr2*, and *Siglec1*, were downregulated before overt loss of the macrophage population in *Cx3cr1*Cre *Tfam^f/f^* (Figure 3B). Genes involved in cholesterol and lipid metabolism were also dysregulated (Figure 3C). Consistent with altered lipid handling, Nile Red staining revealed increased accumulation of neutral lipids in *Tfam*-deficient resident cardiac macrophages (Figure 3D).

The buildup of intracellular lipids can trigger cellular stress responses, which in turn compromises cell viability ^64^. Consistent with the observed macrophage loss in adult mice, our transcriptomic analysis additionally identified altered cellular stress and apoptosis-associated programs (Figure 3E and Supplementary Figure 3F). Flow cytometry showed an increased frequency of Annexin V^+^ resident cardiac macrophages in *Cx3cr1*Cre *Tfam^f/f^* mice (Figure 3F), consistent with early apoptosis. Cell cycle-associated transcriptional programs were also altered (Figure 3G), and the proportion of Ki67⁺ resident macrophages were reduced (Figure 3H), indicating decreased representation of cells in active phases of the cell cycle. Finally, genes associated with phagocytosis and efferocytosis, antigen processing and presentation, cytokine production and cytokine receptor signaling were broadly altered in *Tfam*-deficient macrophages (Supplementary Figure 3G-I).

Together, these findings define a temporal sequence in which loss of TFAM and mtDNA, altered metabolic and identity-associated transcription, neutral-lipid accumulation, increased Annexin V staining, and reduced Ki67 expression preceded the numerical decline of resident cardiac macrophages.

### Cx3cr1-lineage *Tfam* deletion increases cardiac injury and reduces survival during doxorubicin treatment

Resident cardiac macrophages participate in tissue homeostasis and repair in several forms of cardiovascular injury. We therefore investigated whether the macrophage phenotype associated with Cx3cr1-lineage *Tfam* deletion influenced the response to DOX. Adult mice received weekly intraperitoneal injections of DOX at 5 mg/kg for up to five weeks, corresponding to a maximum cumulative dose of 25 mg/kg (Figure 4A). Survival was monitored throughout the study. In separate cohorts, plasma markers of cardiac injury were assessed at baseline and 15 days after the first injection, and histological and functional analyses were performed at day 15. At this point, no genotype-dependent difference in survival had yet emerged, minimizing the potential influence of differential mortality on these analyses.

**Figure 4.**
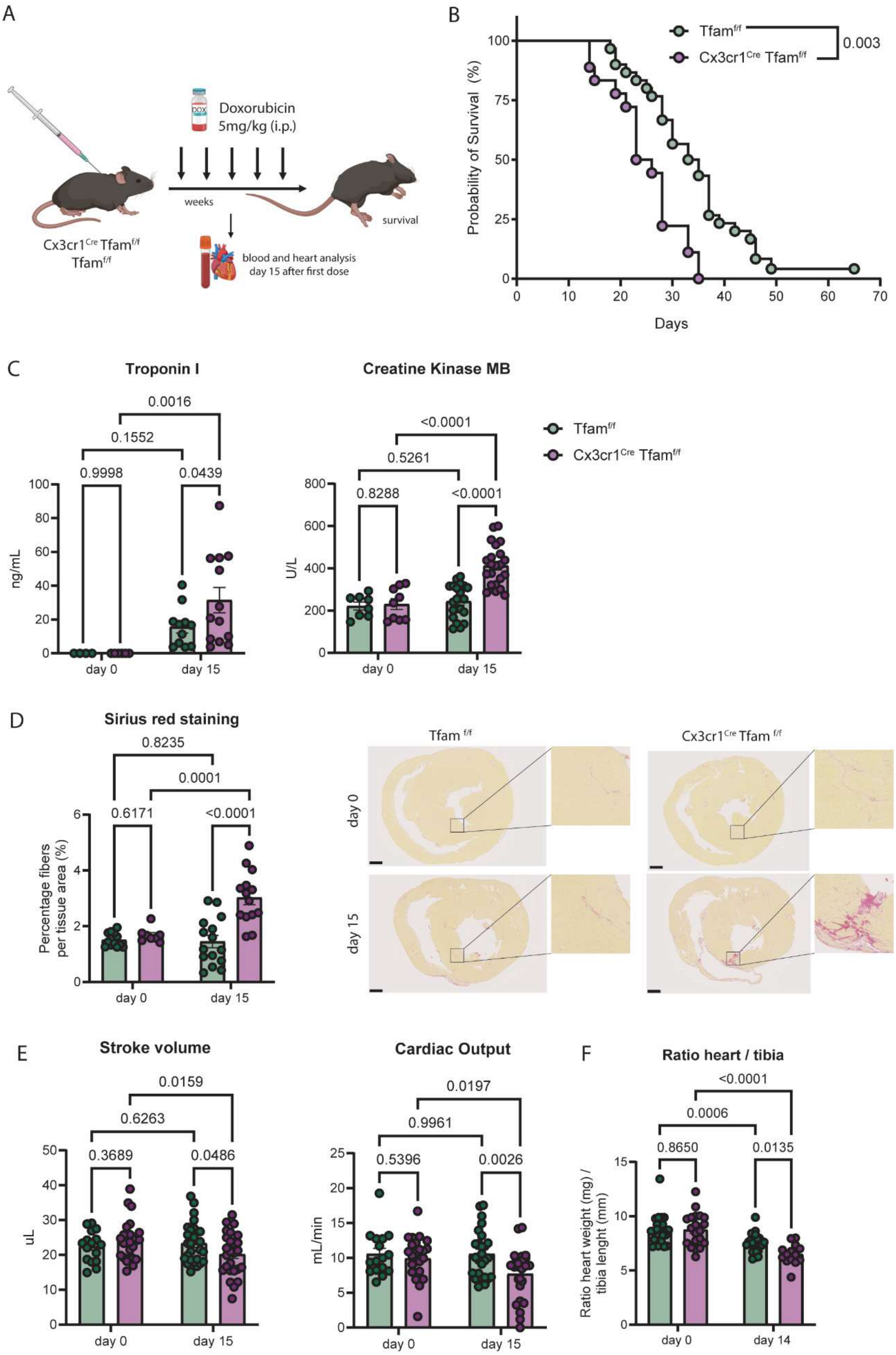
*Cx3cr1*-lineage *Tfam* deletion increases cardiac injury and reduces survival during doxorubicin treatment. **A,** Schematic of the doxorubicin treatment and analysis protocol. Adult mice received weekly intraperitoneal injections of DOX (DOX; 5 mg/kg) for up to 5 weeks, corresponding to a maximum cumulative dose of 25 mg/kg. Survival was monitored throughout the study. Blood and heart samples were collected 15 days after the first DOX injection in separate cohorts, before the emergence of genotype-dependent mortality. **B**, Kaplan–Meier survival curves for DOX-treated *Tfam^f/f^* and *Cx3cr1*Cre *Tfam^f/f^* mice (n=18–30 ice per group). Statistical significance was assessed using the log-rank Mantel–Cox test. **C**, Plasma concentrations of cardiac troponin I and creatine kinase-MB (CK-MB) at baseline and 15 days after the first DOX injection (n=9–21 mice per group). **D**, Myocardial collagen deposition assessed by Sirius Red staining at baseline and day 15. The graph shows Sirius Red-positive area as a percentage of total tissue area (n=8–15 mice per group). Representative heart sections and enlarged views of the indicated regions are shown. Scale bars, 500 μm. **E**, Stroke volume and cardiac output measured by echocardiography at baseline and day 15 (n=16– 26 mice per group). **F**, Heart weight normalized to tibia length at baseline and day 15 (n=14–25 mice per group). Data in **C–F** are shown as individual biological replicates with mean±SEM. Statistical significance was assessed by 2-way ANOVA. Exact *P* values are shown in the figure.

*Cx3cr1*^Cre^ *Tfam^f/f^* mice exhibited reduced survival during DOX administration compared with control littermates (Figure 4B). Because constitutive Cx3cr1-Cre-mediated *Tfam* deletion affects macrophages in multiple organs, we next determined whether the reduced survival was accompanied by increased cardiac injury, by analysing cardiac function and damage. Baseline plasma concentrations of creatine kinase-MB (CK-MB) and cardiac troponin I were comparable between genotypes. Fifteen days after treatment initiation, both markers were higher in *Cx3cr1*^Cre^ *Tfam^f/f^* mice than in controls, consistent with increased cardiac injury (Figure 4C). Histological analysis similarly revealed increased myocardial collagen deposition in *Cx3cr1*^Cre^ *Tfam^f/f^* mice during DOX treatment, whereas no genotype-dependent difference was detected under basal conditions (Figure 4D, Supplementary Figure 4A).

*Cx3cr1*^Cre^ *Tfam^f/f^* mice showed lower stroke volume and cardiac output after DOX treatment, without altered left ventricular ejection fraction (Figure 4E, Supplementary Figure 4B). Heart weight normalized to tibia length was also reduced (Figure 4F), indicating altered cardiac mass or remodeling. Consistent with systemic toxicity, liver injury was also detected in *Cx3cr1*^Cre^ *Tfam^f/f^* mice, whereas the renal parameter examined was not significantly altered (Supplementary Figure 4C-D).

To further validate our findings using an independent model of resident cardiac macrophage depletion, we used CD169-DTR mice. Diphtheria toxin (DT) administration in this model depletes CD169-expressing macrophages in multiple organs, including the heart ^45^. Systemic CD169⁺ macrophage depletion was associated with reduced survival during DOX treatment, increased myocardial fibrosis and plasma CK-MB, reduced stroke volume and cardiac output, and lower heart weight normalized to tibia length (Supplementary Figure 4E-I). The concordant cardiac phenotypes observed in the two models supports a protective contribution of macrophage populations during DOX exposure.

### *Igf1* marks cardiac resident-like macrophages and is associated with the human response to doxorubicin

To characterize the cardiac myeloid compartment during DOX exposure, we performed scRNA-seq of cardiac CD45^+^CD11b^+^CD19^-^CD3^-^Ly6G^-^ cells 15 days after treatment initiation. The dataset identified classical monocytes (*Ccr2*, *Ly6c2* and *Chil3*), non-classical monocytes (*Nr4a1*, *Ear2*, *Adgre4*, *Eno3* and *Ace*), a transcriptionally distinct Lyst-expressing monocyte population (*Lyst*, *Macf1*, *Neat1*, *Pde4b* and *Spag9*), and several macrophage populations (Figure 5A and Supplementary Figure 5A-B). Macrophages were less abundant in *Cx3cr1*^Cre^ *Tfam^f/f^* hearts than in control hearts, whereas the representation of classical, non-classical, and Lyst-expressing monocyte populations was broadly preserved (Figure 5A and Supplementary Figure 5C). Flow cytometry independently confirmed a reduction in the absolute number of cardiac macrophages without a significant change in monocyte numbers (Figure 5B).

**Figure 5.**
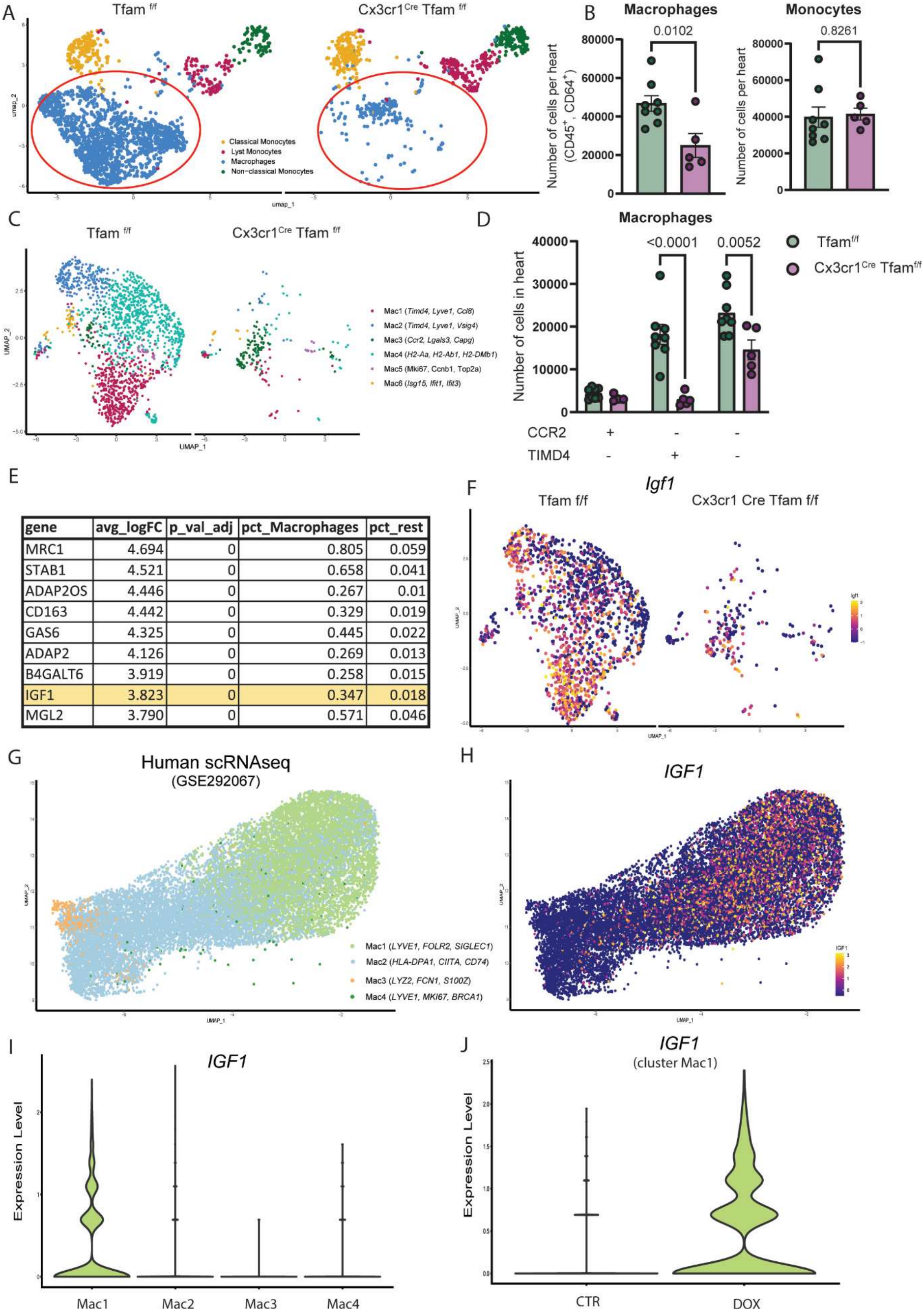
*Igf1* marks resident cardiac macrophages in mice, and *IGF1* is enriched in resident-like human cardiac macrophages following doxorubicin exposure. **A,** UMAP visualization of scRNA-seq data from cardiac monocytes and macrophages isolated from *Tfam^f/f^* and *Cx3cr1*^Cre^ *Tfam^f/f^* mice 15 days after the first DOX injection. Cells are colored according to the indicated monocyte and macrophage populations and displayed separately by genotype. The red outlines indicate the cardiac macrophage compartment. For each genotype, the dataset was generated from 3 pooled hearts. **B**, Absolute numbers of cardiac macrophages and monocytes determined by flow cytometry 15 days after the first DOX injection (n=5–8 mice per group). **C**, UMAP visualization of subclustered cardiac macrophages from *Tfam^f/f^* and *Cx3cr1*^Cre^ *Tfam^f/f^* hearts, displayed separately by genotype. Macrophage populations were annotated according to the indicated marker genes. For each genotype, the dataset was generated from 3 pooled hearts. **D**, Absolute numbers of CCR2⁺TIMD4⁻, CCR2⁻TIMD4⁺, and CCR2⁻TIMD4⁻ cardiac macrophages determined by flow cytometry 15 days after the first DOX injection (n=5–8 mice per group). **E**, Genes enriched in cardiac macrophages relative to other CD45⁺ cardiac immune populations under steady-state conditions, ranked by decreasing average log₂ fold change. Genes with an adjusted *P*<0.05 and expression in >25% of macrophages are shown. *Igf1* is highlighted. **F**, UMAP feature plot showing *Igf1* expression in cardiac macrophage populations from *Tfam^f/f^* and *Cx3cr1*^Cre^ *Tfam^f/f^* mice 15 days after the first DOX injection (n = 3 pooled hearts per genotype). **G**, UMAP visualization of macrophage populations identified by reanalysis of the published human cardiac single-nucleus RNA-sequencing dataset. Clusters were annotated according to the indicated marker genes. **H**, UMAP feature plot showing *IGF1* expression across human cardiac macrophage populations. **I**, Violin plots showing the distribution of *IGF1* expression across human cardiac macrophage populations. **J**, Violin plots showing *IGF1* expression in the resident-like Mac1 macrophage population from control and DOX-exposed human cardiac samples. Data in **B** and **D** are shown as individual biological replicates with mean±SEM. Statistical significance in **B** was assessed using an unpaired 2-tailed Student *t* test. Statistical significance in **D** was assessed using multiple unpaired 2-tailed Student’s t-tests with Šídák’s multiple comparisons correction. Exact *P* values are shown in the figure.

Macrophage subclustering identified resident-like, antigen-presentation-associated, proliferative, interferon-associated, and monocyte-derived populations (Figure 5C and Supplementary Figure 5D. The populations most markedly underrepresented in *Cx3cr1*^Cre^ *Tfam^f/f^* hearts included Mac1 and Mac2, which expressed *Timd4*, *Lyve1*, *Ccl8*, or *Vsig4*, as well as an MHC-II-associated population expressing *H2-Ab1, H2-Aa*, and *H2-DMb1*. By contrast, the relative representation of proliferative macrophages expressing *Mki67*, *Top2a*, and *Ccnb1* and interferon-associated macrophages expressing *Ifit1, Ifit2, Ifit3*, and *Isg15* was less affected. Flow cytometry confirmed that the principal numerical reduction occurred within resident cardiac macrophage populations (Figure 5D and Supplementary Figure 5E). No significant genotype-dependent differences were detected in the circulating leukocyte populations examined at the corresponding time point (Supplementary Figure 5F-G). This result supports a prominent cardiac immune phenotype following DOX treatment.

Under steady-state conditions, *Igf1* was among the genes most strongly enriched in cardiac macrophages relative to other cardiac immune populations (Figure 5E and Supplementary Figure 6A-B). After DOX administration, *Igf1* expression was concentrated in resident-like macrophage populations that were underrepresented in *Cx3cr1*^Cre^ *Tfam^f/f^* hearts (Figure 5F).

We next reanalyzed a published human cardiac single-nucleus RNA-sequencing dataset from DOX exposed and control samples. Macrophage subclustering identified four distinct macrophage subsets, classified as Mac1 (*LYVE1, FOLR2, SIGLEC1*), Mac2 (*HLA-DPA1, CD74, CIITA*), Mac3 (*LYZ2*, *FCN1, S100Z*) and Mac4 (*LYVE1, MKI67, BRCA1*), which resemble the populations described above in mice (Figure 5G and Supplementary Figure 6C). *IGF1* expression was concentrated in the resident-like Mac1 population and was higher in nuclei obtained from DOX-exposed samples than in controls (Figure 5H-J and Supplementary Figure 6D). These mouse and human observations identify IGF-1 as a candidate resident macrophage-associated reparative signal during DOX injury.

### IGF-1 rescues selected features of the Cx3cr1-lineage *Tfam*-deficient phenotype and mitigates doxorubicin cardiotoxicity

IGF-1 has established biological effects on several cardiac and vascular cell populations ^39,47,48,50^. Moreover, resident cardiac macrophages have been identified as an important source of IGF-1 in cardiovascular conditions including adaptive cardiac growth, hypertension, and atherosclerosis ^39,65^. Because resident-like cardiac macrophages expressing *Igf1* were reduced in *Cx3cr1*^Cre^ *Tfam^f/f^* mice during doxorubicin treatment, we investigated whether this alteration was associated with a diminished cardiac IGF-1 response. *Cx3cr1*^Cre^ *Tfam^f/f^* mice and control littermates received weekly injections of DOX at 5 mg/kg, and IGF-1 protein was measured in whole-heart homogenates 15 days after treatment initiation. DOX increased cardiac IGF-1 concentrations in control mice, whereas this response was attenuated in *Cx3cr1*^Cre^ *Tfam^f/f^* mice (Figure 6A). This finding is consistent with resident cardiac macrophages contributing to the local IGF-1 response.

**Figure 6.**
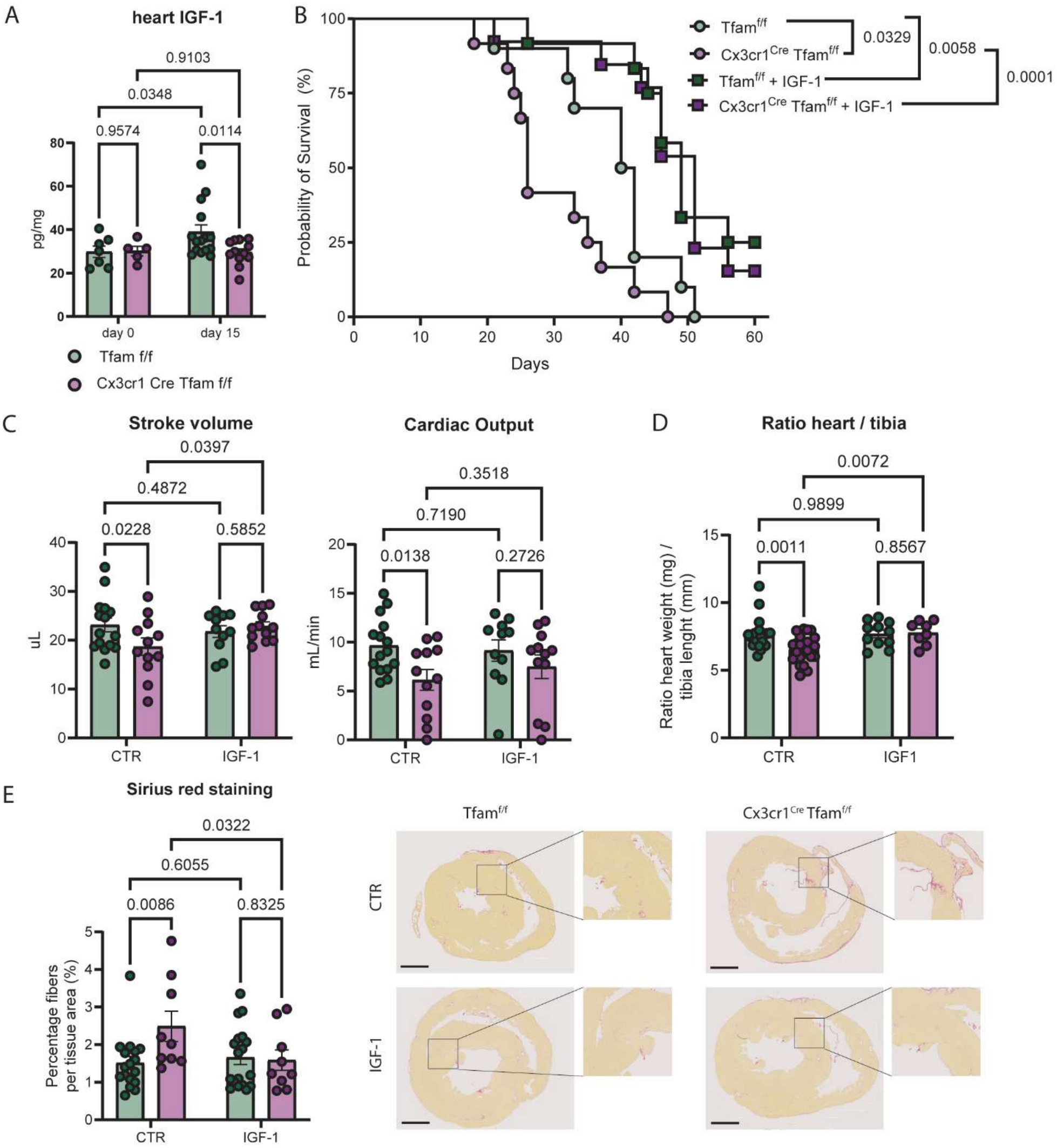
IGF-1 rescues selected features of the *Cx3cr1*-lineage *Tfam*-deficient phenotype during doxorubicin treatment. **A**, Cardiac IGF-1 protein concentrations measured by ELISA in *Tfam^f/f^* and *Cx3cr1*^Cre^ *Tfam^f/f^* mice at baseline and 15 days after the first DOX injection (n=5–15 mice per group). **B**, Kaplan–Meier survival curves for DOX-treated *Tfam^f/f^* and *Cx3cr1*^Cre^ *Tfam^f/f^* mice receiving either vehicle control (CTR) or recombinant IGF-1 3 times per week throughout the treatment period (n=10–13 mice per group). Statistical significance was assessed using the log-rank Mantel–Cox test. **C**, Stroke volume and cardiac output measured by echocardiography 15 days after the first DOX injection in *Tfam^f/f^* and *Cx3cr1*^Cre^ *Tfam^f/f^* mice treated with vehicle or IGF-1 (n=10–12 mice per group). **D,** Heart weight normalized to tibia length at day 15 after first DOX administration in *Tfam^f/f^* and *Cx3cr1*^Cre^ *Tfam^f/f^* mice treated with vehicle or IGF-1 (n=8–23 mice per group). **E**, Myocardial collagen deposition assessed by Sirius Red 15 days after the first DOX injection in *Tfam^f/f^* and *Cx3cr1*^Cre^ *Tfam^f/f^* mice treated with vehicle or IGF-1. Sirius Red-positive area expressed as a percentage of total tissue area (n=9–18 mice per group). Representative heart sections and enlarged views of the indicated regions. Scale bars, 500 μm. Data in **A, C, D** and **E** are shown as individual biological replicates with mean±SEM. Statistical significance was assessed by 2-way ANOVA followed by uncorrected Fisher’s LSD multiple comparisons test. Exact *P* values are shown in the figure.

We next asked whether systemic IGF-1 could compensate for selected features of the phenotype associated with Cx3cr1-lineage *Tfam* deficiency. *Cx3cr1*^Cre^ *Tfam^f/f^* mice and control littermates received recombinant IGF-1 during DOX treatment. IGF-1 administration improved survival and attenuated the reductions in stroke volume and cardiac output observed in DOX-treated *Cx3cr1*^Cre^ *Tfam^f/f^* mice (Figure 6B-C). IGF-1 also reduced the enhanced myocardial collagen deposition associated with Cx3cr1-lineage *Tfam* deficiency (Figure 6D-E). These findings demonstrate that exogenous IGF-1 can rescue selected features of the Cx3cr1-lineage *Tfam*-deficient phenotype.

Having established that IGF-1 could compensate for selected features of the mutant phenotype, we next evaluated its broader protective potential in an independent mouse model of anthracycline-induced cardiotoxicity ^11^. Wild-type CD1 received recombinant human IGF-1 (40 ng/g body weight) before being exposed to DOX (5mg/Kg). Body weight and clinical condition were monitored throughout the experiment (Supplemental Figure 7A). Systemic IGF-1 administration improved survival during DOX treatment and reduced plasma concentrations of CK-MB and cardiac troponin I (Figure 7A-B). Histological analysis also revealed reduced myocardial collagen deposition four weeks after the first DOX injection (Figure 7C and Supplemental Figure 7B). However, echocardiographic analysis at 6 weeks post treatment initiation did not demonstrate a corresponding improvement in the cardiac functional measurements analyzed (Supplementary Figure 7C). Thus, systemic IGF-1 reduced selected biochemical and histological manifestations of DOX toxicity.

**Figure 7.**
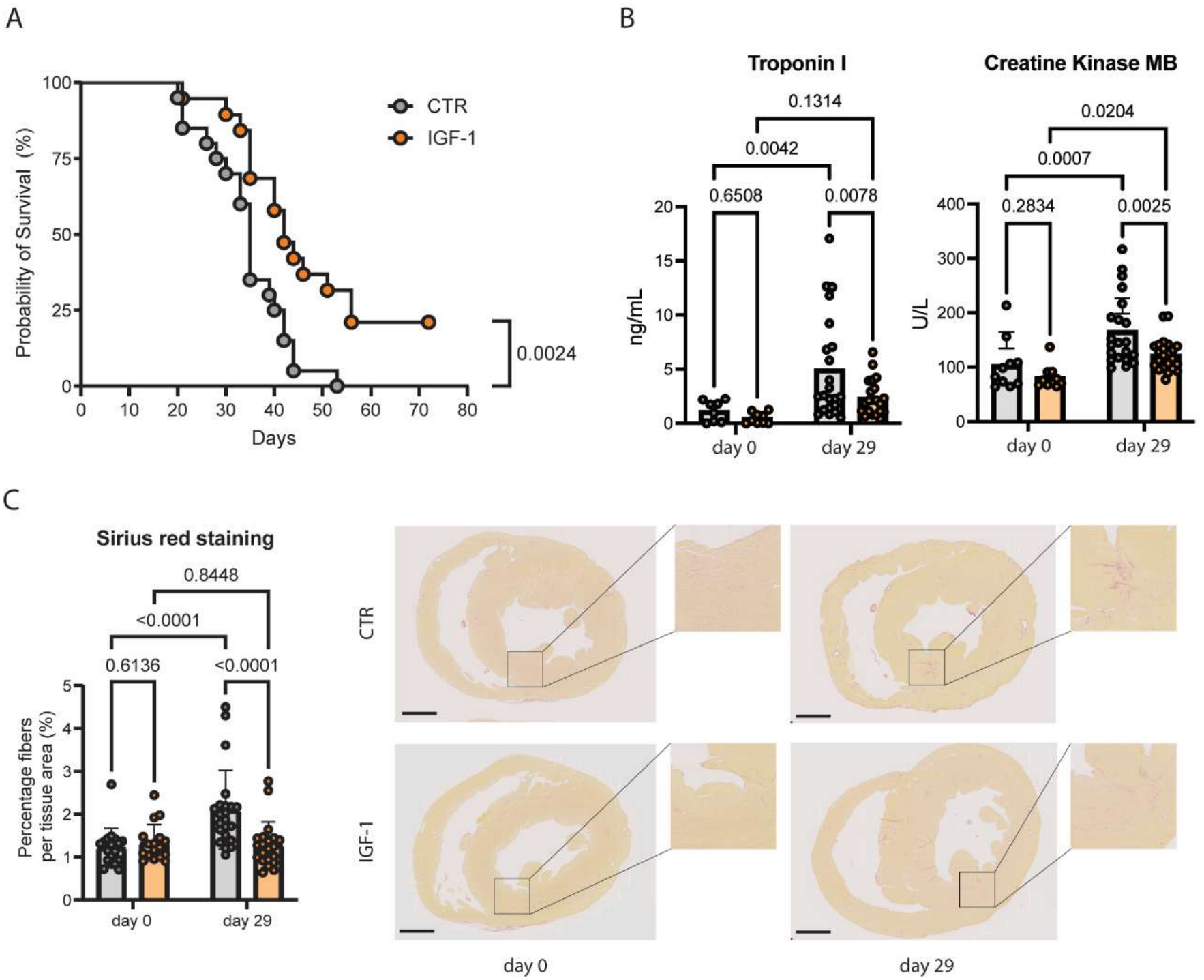
Systemic IGF-1 improves survival and reduces cardiac injury and fibrosis during doxorubicin treatment. **A**, Kaplan–Meier survival curves for wild type mice treated with DOX and either vehicle control (CTR) or recombinant IGF-1 administered 3 times per week throughout the treatment period (n=19–20 mice per group). Statistical significance was assessed using the log-rank Mantel–Cox test. **B**, Plasma concentrations of cardiac troponin I and creatine kinase-MB (CK-MB) at baseline and 29 days after the first DOX injection in mice treated with vehicle or IGF-1 (n=8–22 mice per group). **C**, Myocardial collagen deposition assessed by Sirius Red staining at baseline and day 29 after the first DOX injection. The graph shows Sirius Red-positive area as a percentage of total tissue area (n=17–22 mice per group). Representative heart sections and enlarged views of the indicated regions are shown. Scale bars, 1 mm. Data in **B** and **C** are shown as individual biological replicates with mean±SEM. Statistical significance was assessed by 2-way ANOVA followed by uncorrected Fisher’s LSD multiple comparisons test. Exact *P* values are shown in the figure.

Together, these results show that systemic IGF-1 can compensate for selected cardiac alterations associated with Cx3cr1-lineage *Tfam* deficiency and can reduce biochemical, histological, and survival-related manifestations of doxorubicin toxicity in an independent wild-type mouse model. These findings support IGF-1 as a candidate macrophage-associated reparative pathway and provide a rationale for further evaluation of IGF-1-based cardioprotection during anthracycline treatment.

## DISCUSSION

Resident cardiac macrophages contribute to cardiac development and homeostasis through functions that include angiogenesis ^23^, lymphatic remodeling ^66^, electrical conduction ^30,67^, clearance of damaged cells ^32,68^, and regulation of local immune responses ^34^. Our findings identify TFAM-dependent mitochondrial integrity as an important determinant of the identity and postnatal persistence of these cells. Constitutive *Tfam* deletion in the Cx3cr1 lineage was associated with reduced mtDNA, altered metabolic and functional properties in macrophages, early loss of resident macrophage-associated transcriptional programs, neutral-lipid accumulation, increased Annexin V staining, and reduced Ki67 expression. These abnormalities preceded the progressive decline of CCR2⁻TIMD4⁺ cardiac macrophages. During DOX treatment, Cx3cr1^Cre^ *Tfam^f/f^* mice exhibited greater myocardial injury, fibrosis, and hemodynamic impairment, together with reduced survival. Systemic depletion of CD169⁺ macrophages produced a concordant phenotype. Finally, our data identify IGF-1 as a candidate macrophage-associated reparative pathway and show that systemic recombinant IGF-1 mitigates selected manifestations of DOX toxicity.

Cellular metabolism is increasingly recognized as an important determinant of macrophage identity and function across tissues ^69–71^. OXPHOS is a prominent metabolic feature of several tissue-resident macrophage populations and has been associated with their differentiation, functional specialization, and maintenance ^42–44^. In resident cardiac macrophages, *Tfam* deficiency was accompanied by reduced expression of mitochondrially encoded and OXPHOS-associated genes, together with increased expression of several glycolysis-associated genes. These findings extend the immunometabolic framework to the cardiac macrophage compartment and indicate that TFAM-dependent mitochondrial integrity is required to preserve its characteristic transcriptional state.

A notable feature of the phenotype was its temporal progression. CCR2⁻TIMD4⁺ cardiac macrophage numbers were initially preserved at 3 weeks of age, despite the presence of transcriptional and cellular abnormalities. These early alterations included reduced expression of resident macrophage identity and functional genes, such as *Timd4, Lyve1, Cd163, Folr2,* and *Siglec1*, as well as changes in lipid metabolism, stress-response, cell-cycle, and macrophage functional programs. The subsequent reduction in resident macrophage numbers from 5 weeks of age suggests that loss of identity and cellular fitness precedes population decline. The data therefore support a requirement for TFAM in the postnatal identity and persistence of this population.

The association among mitochondrial perturbation, altered lipid metabolism, cellular stress, and resident macrophage loss resembles observations made in other tissue macrophage compartments. Like resident cardiac macrophages, alveolar macrophages arise predominantly from fetal progenitors, establish themselves early in life, and are maintained locally ^72,73^. In alveolar macrophages, TFAM deficiency impairs maturation and long-term maintenance and is accompanied by cholesterol accumulation, ATF4-associated cellular stress, cell-cycle arrest and apoptosis ^42^. The neutral-lipid accumulation, increased Annexin V staining, and reduced Ki67 expression observed in cardiac macrophages suggest that related processes may contribute to their progressive loss. Lipid dysregulation, cellular stress, altered cycling, and reduced viability could represent interconnected or parallel consequences of mitochondrial dysfunction.

The functional consequences of *Tfam* deletion were initially examined in LPMs, which showed altered metabolic dependency and impaired efferocytosis. These experiments establish that *Tfam* deletion has functional consequences in tissue macrophages but should not be directly extrapolated to resident cardiac macrophages, which are conditioned by a distinct tissue environment. Direct assessment of metabolic dependency and efferocytosis in cardiac macrophages would therefore strengthen the connection between mitochondrial dysfunction and impaired cardiac macrophage function. This is particularly relevant during DOX injury, when defective clearance of damaged cardiomyocytes could prolong inflammation and contribute to pathological remodeling.

The immune system is increasingly recognized as a regulator of anthracycline-induced cardiac injury. Resident cardiac macrophages are well positioned to participate in this response through clearance of injured cells, regulation of inflammatory-cell recruitment, communication with cardiomyocytes and stromal cells, and modulation of tissue remodeling. In our study, *Cx3cr1-*Cre *Tfam^f/f^* mice showed a preferential reduction of CCR2^-^TIMD4^+^ cardiac macrophages under steady-state conditions and a broader reduction in resident-like CCR2^-^TIMD4^-^ macrophage populations during DOX treatment. These changes were associated with increased plasma markers of cardiac injury, myocardial fibrosis, reduced stroke volume, and reduced cardiac output. These observations support increased myocardial vulnerability when the resident macrophage compartment is numerically and functionally compromised.

The absence of a significant reduction in left ventricular ejection fraction in Cx3cr1^Cre^ *Tfam*^f/f^ mice at the analyzed time point does not exclude a relevant cardiac phenotype. Stroke volume and cardiac output can decline despite preserved ejection fraction when ventricular volumes, cardiac mass, loading conditions, or systemic physiology are altered. The reduction in heart weight normalized to tibia length may indicate altered cardiac growth, atrophy, or remodeling and is therefore potentially relevant to the interpretation of the hemodynamic phenotype.

Mortality following DOX treatment should be interpreted separately from the direct cardiac measurements, as both Cx3cr1-Cre-mediated *Tfam* deletion and CD169-DTR-mediated macrophage depletion affect macrophage populations beyond the heart. Consequently, alterations in macrophage function in other organs, such as the liver, spleen, or lung, may contribute to the reduced survival observed in both models. Nevertheless, the concordant myocardial phenotypes support a protective role for macrophages in DOX-induced cardiotoxicity, although the specific contribution of cardiac versus extracardiac macrophages to mortality remains unresolved.

Our transcriptional analyses identified *Igf1* as a prominent feature of resident-like cardiac macrophages. *Igf1* was enriched in mouse cardiac macrophages relative to other cardiac immune populations and was expressed by resident-like macrophage subsets that were reduced in *Cx3cr1*^Cre^ *Tfam^f/f^* mice. Reanalysis of human cardiac single-nucleus RNA-sequencing data ^21^ similarly identified IGF-1 expression in a resident-like macrophage population and suggested increased expression following DOX exposure. These cross-species findings are consistent with an IGF-1-associated reparative response driven by cardiac macrophages, as described in atherosclerosis and hypertension ^39,65^. IGF-1 has pleiotropic effects on the cardiovascular system, including promotion of cardiomyocyte survival and growth, stimulation of endothelial-cell proliferation and angiogenesis, regulation of fibroblast activity, and modulation of immune responses ^39,47–50^. Because resident cardiac macrophages occupy niches close to cardiomyocytes, vascular cells, and stromal populations, macrophage-derived factors could coordinate several components of tissue repair 39,74,75.

Previous studies have implicated macrophage-derived IGF-1 in adaptive cardiac growth and responses to mechanical stress. Our findings extend these observations by showing that the induction of cardiac IGF-1 after DOX administration was attenuated in *Cx3cr1*^Cre^ *Tfam^f/f^* mice. This result is consistent with resident cardiac macrophages contributing to the local IGF-1 response through their numerical loss, functional impairment, or both. Nevertheless, measurements in whole-heart homogenates cannot establish the cellular source of IGF-1. The reduced cardiac concentration could also reflect altered production by other cardiac populations or broader changes in tissue composition.

Systemic recombinant IGF-1 improved survival and reduced cardiac injury markers and fibrosis in DOX-treated wild-type mice. IGF-1 also improved selected functional and histological measurements in *Cx3cr1*^Cre^ *Tfam^f/f^* mice. These experiments demonstrate that exogenous IGF-1 can mitigate selected manifestations of DOX toxicity and compensate, at least partially, for the phenotype associated with *Cx3cr1*-lineage *Tfam* deficiency. However, pharmacological rescue with a pleiotropic systemic factor does not establish that loss of macrophage-derived IGF-1 caused the phenotype. Exogenous IGF-1 could act directly on cardiomyocytes, endothelial cells, fibroblasts, vascular smooth muscle cells, immune populations, or extracardiac tissues.

In conclusion, our study establishes that TFAM-dependent mitochondrial integrity supports the identity and postnatal persistence of resident cardiac macrophages. Broad macrophage perturbation was associated with increased myocardial injury and reduced overall tolerance to DOX, although the respective contributions of cardiac and extracardiac macrophage populations to survival cannot yet be separated. Our findings further identify IGF-1 as a candidate macrophage-associated reparative pathway and demonstrate that systemic IGF-1 can mitigate selected features of DOX toxicity.

## ACKNOWLEDGEMENTS

We are grateful to members of the D.S. laboratory for discussions and critical reading of the manuscript. We thank the staff at the CNIC technical units; foremost the animal, cellomics, histology, imagen, genomics, microscopy, and bioinformatics facilities. We thank Dr. Zhen Guo and Dr. Ali Javaheri for generously sharing unpublished raw scRNA-seq data from DOX-treated human samples.

## SUPPLEMENTARY MATERIAL

Supplemental Methods

Figure S1-S7

Data Set

## NON-STANDARD ABBREVIATIONS AND ACRONYMS

OXPHOS: Oxidative Phosphorylation
DOX: Doxorubicin
AIC: Anthracycline-induced cardiotoxicity
mtDNA: Mitochondrial DNA
Tfam: Mitochondria transcription factor A
IGF-1: Insulin-like growth factor 1

---

**Supplemental Figure 1.**
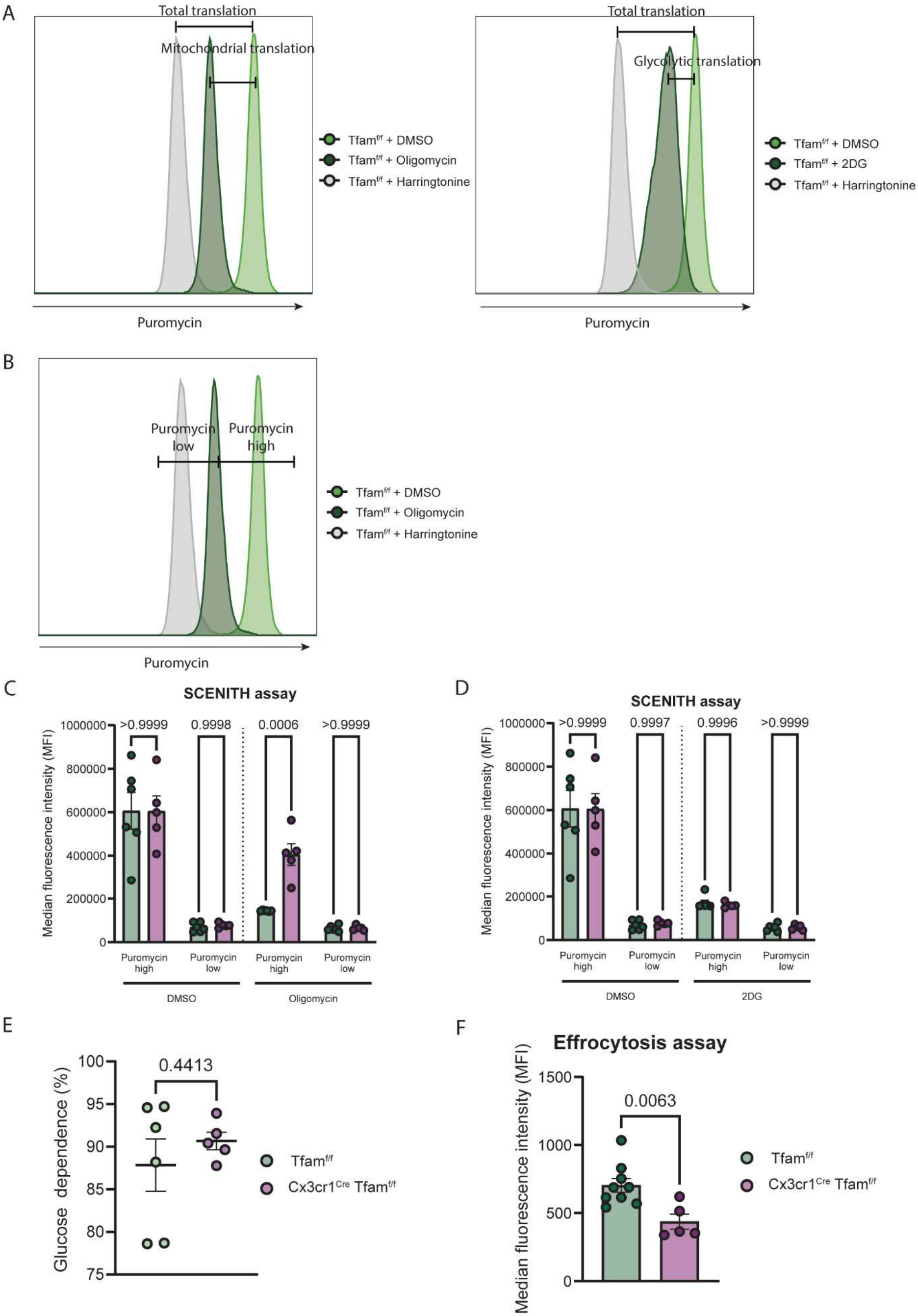
Metabolic dependency and efferocytic capacity of large peritoneal macrophages from *Cx3cr1*^Cre^ *Tfam^f/f^* mice. **A**, Representative SCENITH histograms showing puromycin incorporation in large peritoneal macrophages (LPMs) from control *Tfam^f/f^* mice after treatment with vehicle control (DMSO), oligomycin, 2-deoxy-D-glucose (2-DG), or harringtonine. Harringtonine was used to define the background signal in the absence of translation. The differences in puromycin incorporation between the indicated conditions were used to estimate mitochondrial and glycolytic contributions to protein synthesis. **B**, Representative SCENITH histogram illustrating the gates used to define puromycin-high and puromycin-low LPM populations. **C** and **D**, Puromycin median fluorescence intensity (MFI) in puromycin-high and puromycin-low LPM populations from *Tfam^f/f^* and *Cx3cr1*Cre *Tfam^f/f^* mice after treatment with vehicle or oligomycin (**C**) and vehicle or 2-DG (**D**; n=5–6 mice per group). **E**, SCENITH-derived glucose dependency in LPMs from *Tfam^f/f^* and *Cx3cr1*^Cre^ *Tfam^f/f^* mice (n=5–6 mice per group). **F**, Efferocytosis of CFSE-labeled apoptotic cells by LPMs from *Tfam^f/f^* and *Cx3cr1*^Cre^ *Tfam^f/f^* mice. Efferocytosis was quantified as CFSE MFI among F4/80⁺CD11b⁺CD115⁺ LPMs (n=5–9 mice per group). Data in **C–F** are shown as individual biological replicates with mean±SEM. Statistical significance was assessed by 2-way ANOVA followed by Šídák’s multiple comparisons test in **C** and **D**, and by unpaired 2-tailed Student *t* tests in **E** and **F**. Exact *P* values are shown in the figure. 2-DG indicates 2-deoxy-D-glucose; CFSE, carboxyfluorescein succinimidyl ester; DMSO, dimethyl sulfoxide; LPM, large peritoneal macrophage; MFI, median fluorescence intensity; and SCENITH, single-cell energetic metabolism by profiling translation inhibition.

**Supplementary Figure 2.**
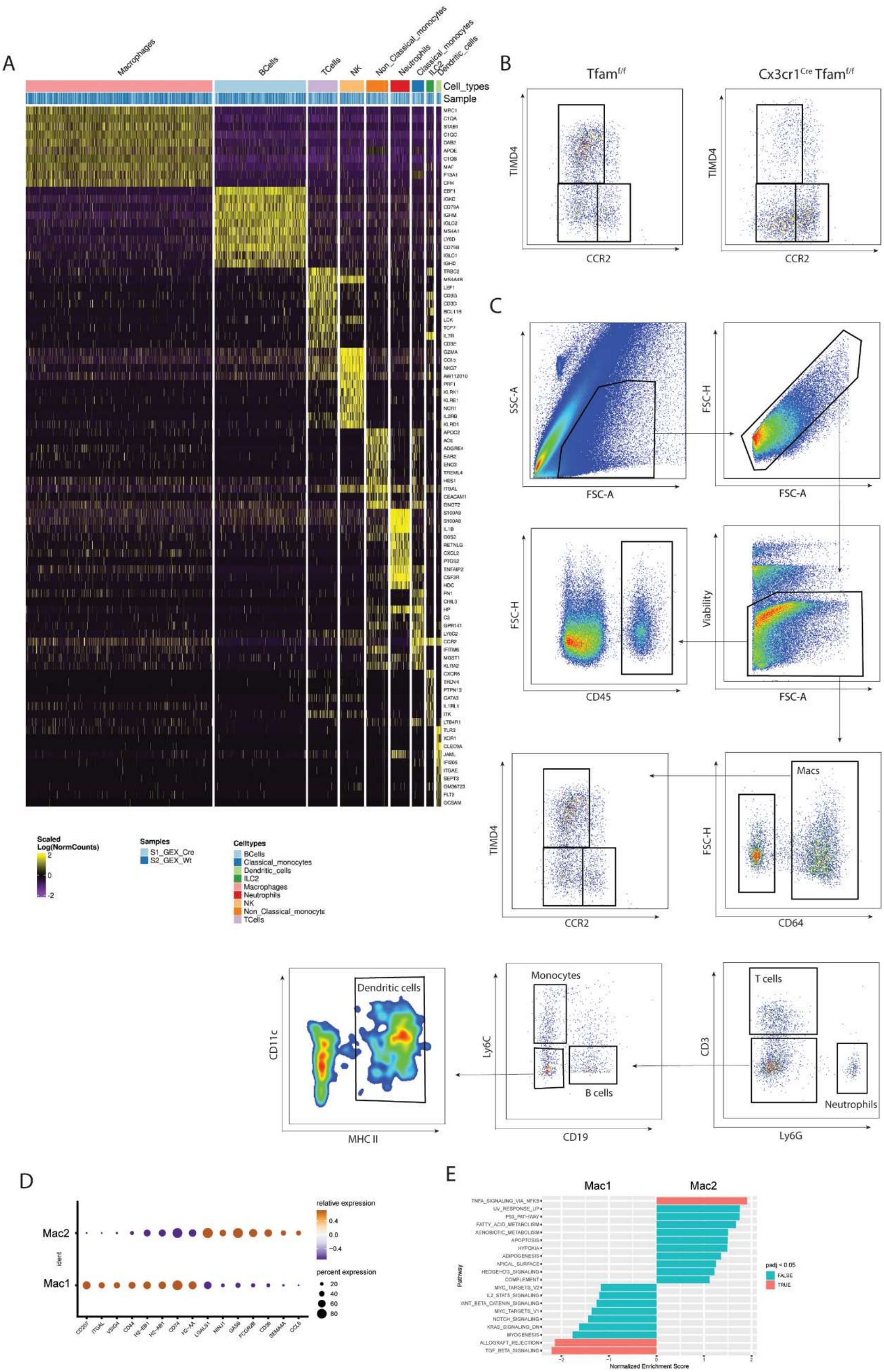
Characterization of cardiac immune populations and resident macrophage subsets. **A**, Heatmap showing the expression of selected canonical markers used to annotate the major cardiac immune populations identified by scRNA-seq. Columns represent individual cells grouped by cell type, and rows represent genes. Expression values are scaled log-normalized counts. **B**, Representative flow cytometric plots showing the distribution of CCR2⁺TIMD4⁻, CCR2⁻TIMD4⁺, and CCR2⁻TIMD4⁻ cardiac macrophages among CD45⁺CD64⁺ cells from *Tfam^f/f^* and *Cx3cr1*^Cre^ *Tfam^f/f^* mice. Numbers indicate the percentage of cells within the corresponding parent population. **C**, Representative flow-cytometric gating strategy used to identify viable singlets and the principal cardiac immune-cell populations analyzed in the study, including CD64⁺ macrophages, monocytes, dendritic cells, B cells, T cells, neutrophils, and other myeloid cells. CCR2 and TIMD4 expressions were used to define cardiac macrophage subsets within the CD45⁺CD64⁺ population. Numbers indicate the percentage of cells within the corresponding parent gate. **D**, Dot plot showing selected genes differentially expressed between the Mac1 and Mac2 *Timd4*-expressing resident cardiac macrophage populations. Dot size indicates the percentage of cells expressing each gene, and color indicates scaled average expression within each population. **E**, Gene set enrichment analysis of pathways differentially enriched in Mac1 and Mac2 *Timd4*-expressing resident cardiac macrophages. Bars indicate normalized enrichment scores. Positive values indicate enrichment in Mac2, whereas negative values indicate enrichment in Mac1. Pathways meeting the prespecified significance threshold are indicated in red.

**Supplementary Figure 3.**
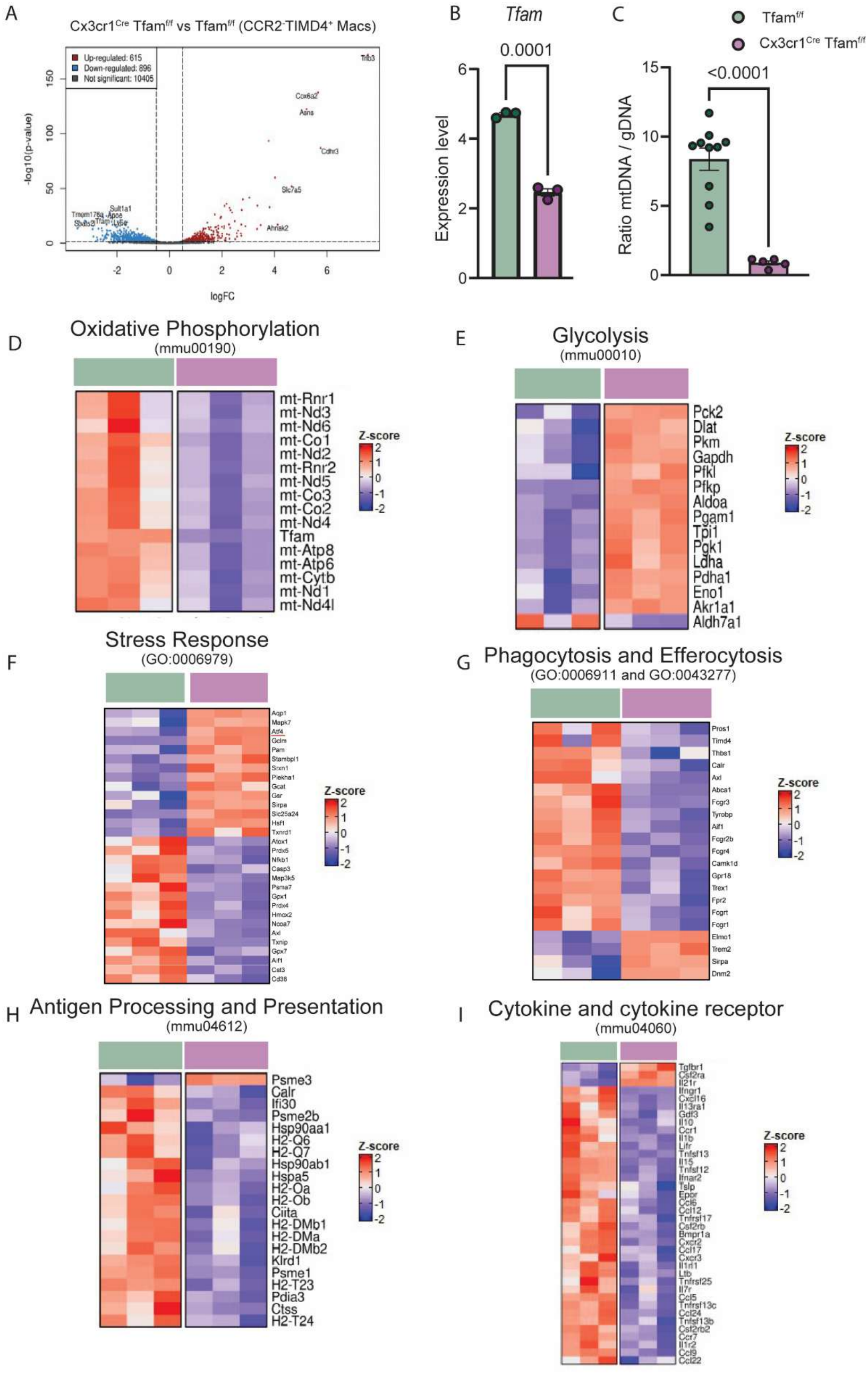
Transcriptional and mitochondrial alterations in resident cardiac macrophages from 3-week-old *Cx3cr1*^Cre^ *Tfam^f/f^* mice. **A**, Volcano plot showing differential gene expression in sorted CCR2⁻TIMD4⁺ resident cardiac macrophages from 3-week-old *Cx3cr1*^Cre^ *Tfam^f/f^* mice relative to *Tfam^f/f^* controls. Red and blue indicate significantly upregulated and downregulated genes, respectively; gray indicates genes that did not meet the prespecified significance criteria. **B**, Normalized *Tfam* expression in sorted CCR2⁻TIMD4⁺ resident cardiac macrophages from 3-week-old *Tfam^f/f^* and *Cx3cr1*^Cre^ *Tfam^f/f^* mice, determined by RNA sequencing. **C**, Ratio of mtDNA to nuclear genomic DNA in sorted CCR2⁻TIMD4⁺ resident cardiac macrophages, calculated as 2(−ΔCt) (n=5–10 mice per group). **D–I**, Heatmaps showing the relative expression of selected genes associated with oxidative phosphorylation (**D**), glycolysis (**E**), cellular stress responses (**F**), phagocytosis and efferocytosis (**G**), antigen processing and presentation (**H**), and cytokine–cytokine receptor signaling (**I**) in sorted CCR2⁻TIMD4⁺ resident cardiac macrophages from 3-week-old *Tfam^f/f^* and *Cx3cr1*^Cre^ *Tfam^f/f^* mice. Columns represent biological samples, rows represent genes, and expression values are shown as row-scaled Z scores. For each genotype, n=3 independent samples generated from pooled hearts. Data in **B** and **C** are shown as individual biological replicates with mean±SEM. Data normality was assessed using the Shapiro–Wilk test. Statistical significance in **B** and **C** was then assessed using an unpaired two-tailed Student’s t-test. Exact P values are shown in the figure.

**Supplementary Figure 4.**
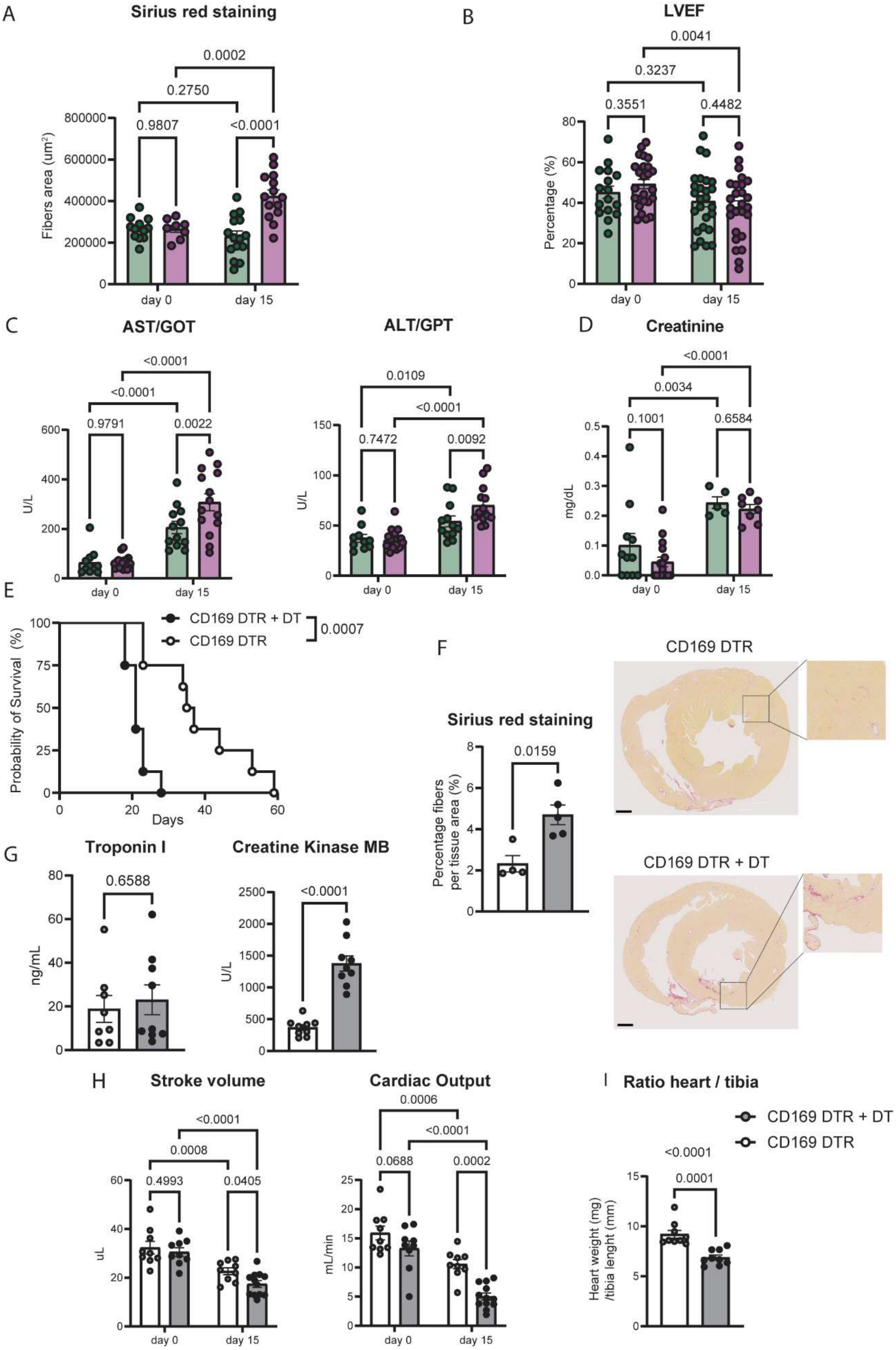
Cardiac and extracardiac responses to doxorubicin in *Cx3cr1*^Cre^ *Tfam^f/f^* and macrophage-depleted CD169-DTR mice. **A**, Myocardial fibrosis in *Tfam^f/f^* and *Cx3cr1*-Cre *Tfam^f/f^* mice at baseline and 15 days after the first DOX injection, quantified as Sirius Red-positive area (n=6–12 mice per group). **B**, Left ventricular ejection fraction (LVEF) assessed by echocardiography in *Tfam^f/f^* and *Cx3cr1*^Cre^ *Tfam^f/f^* mice at baseline and day 15 (n=16–24 mice per group). **C-D**, Plasma concentrations of aspartate aminotransferase/glutamic-oxaloacetic transaminase (AST/GOT) and alanine aminotransferase/glutamic-pyruvic transaminase (ALT/GPT) (**C**) and creatinine (**D**) at baseline and day 15 in *Tfam^f/f^* and *Cx3cr1*^Cre^ *Tfam^f/f^* mice (n=5–13 mice per group). **E**, Kaplan–Meier survival curves for DOX-treated CD169-DTR mice administered diphtheria toxin (DT) or vehicle control (n=8 mice per group). Statistical significance was assessed using the log-rank Mantel–Cox test. **F**, Myocardial collagen deposition assessed by Sirius Red staining in vehicle- and DT-treated CD169-DTR mice 15 days after the first DOX injection. The graph shows Sirius Red-positive area as a percentage of total tissue area (n=4–5 mice per group). Representative heart sections and enlarged views of the indicated regions are shown. Scale bars, 500 μm. **G**, Plasma concentrations of cardiac troponin I and creatine kinase-MB (CK-MB) in vehicle- and DT-treated CD169-DTR mice 15 days after the first DOX injection (n=9 mice per group). **H**, Stroke volume and cardiac output assessed by echocardiography in vehicle- and DT-treated CD169-DTR mice at baseline and day 15 (n=9–12 mice per group). **I**, Heart weight normalized to tibia length in vehicle- and DT-treated CD169-DTR mice 15 days after the first DOX injection (n=9 mice per group). Data in **A–D** and **F–I** are shown as individual biological replicates with mean±SEM. Statistical significance was assessed by 2-way ANOVA followed by uncorrected Fisher’s LSD multiple comparisons test in **A–D** and **H**, by a 2-tailed Mann–Whitney *U* test in **F**, and by unpaired 2-tailed Student *t* tests in **G** and **I**. Exact *P* values are shown in the figure. ALT/GPT indicates alanine aminotransferase/glutamic-pyruvic transaminase; AST/GOT, aspartate aminotransferase/glutamic-oxaloacetic transaminase; CK-MB, creatine kinase-MB; DOX, doxorubicin; DT, diphtheria toxin; and LVEF, left ventricular ejection fraction.

**Supplementary Figure 5.**
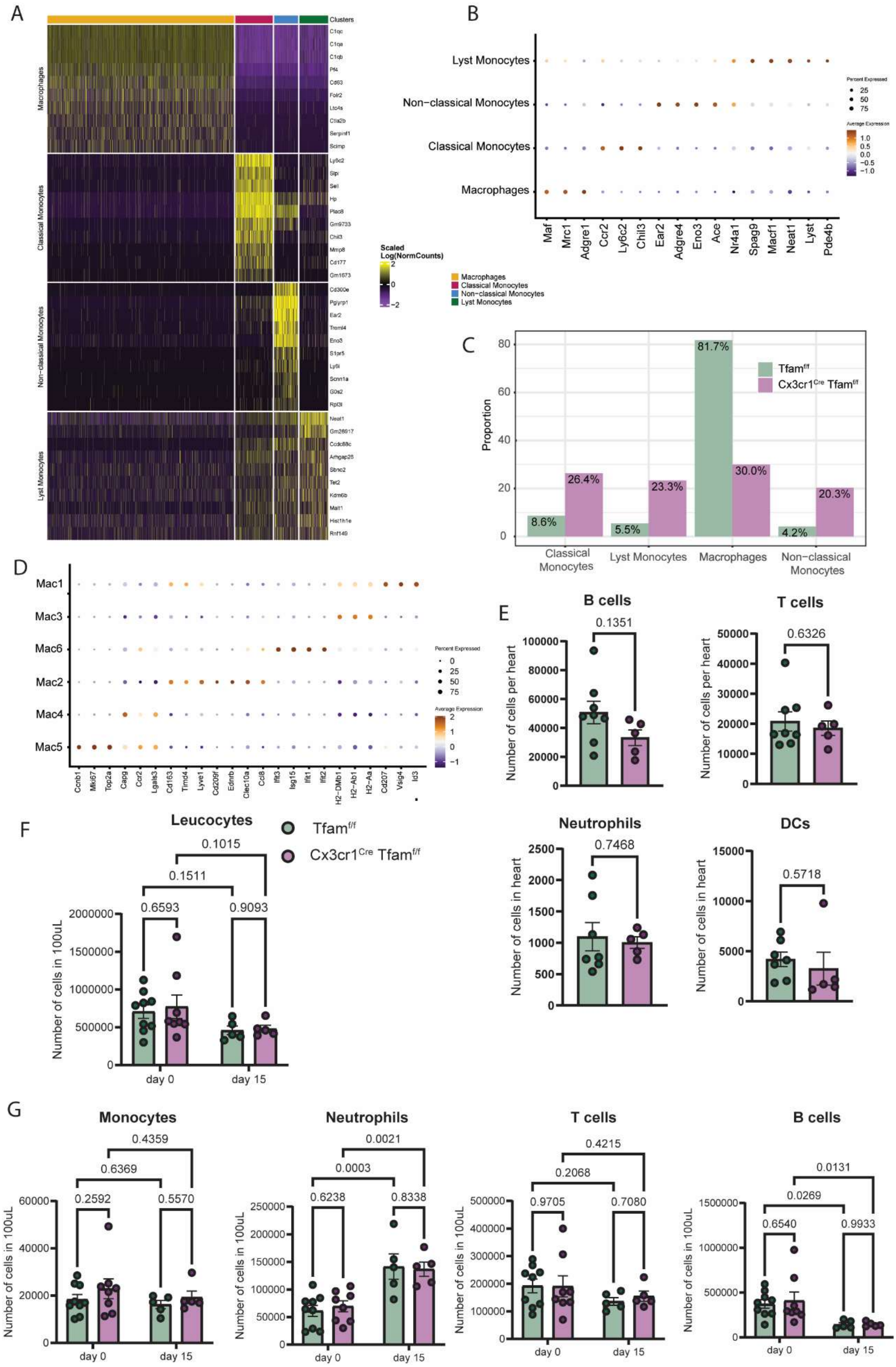
Single-cell and flow-cytometric characterization of cardiac and circulating immune populations after doxorubicin treatment. A, Heatmap showing the expression of selected canonical markers used to annotate the cardiac myeloid populations identified by scRNA-seq 15 days after the first DOX injection. Columns represent individual cells grouped by cell type, and rows represent genes. Expression values are shown as scaled log-normalized counts. **B**, Dot plot showing selected marker genes used to distinguish cardiac macrophages, classical monocytes, nonclassical monocytes, and *Lyst*-expressing monocytes. Dot size indicates the percentage of cells expressing each gene, and color indicates scaled average expression within each population. **C**, Relative abundance of the indicated cardiac macrophage populations in *Tfam^f/f^* and *Cx3cr1*^Cre^ *Tfam^f/f^* hearts 15 days after the first DOX injection. Proportions were calculated relative to the total number of cardiac macrophages recovered from each genotype. **D**, Absolute numbers of cardiac B cells, T cells, neutrophils, and dendritic cells determined by flow cytometry 15 days after the first DOX injection (n=5–8 mice per group). **E**, Dot plot showing selected marker genes used to annotate the cardiac macrophage populations identified by scRNA-seq. Dot size indicates the percentage of cells expressing each gene, and color indicates scaled average expression within each population. **F** and **G**, Flow-cytometric analysis of circulating immune populations in *Tfam^f/f^* and *Cx3cr1*^Cre^ *Tfam^f/f^* mice at baseline and 15 days after the first DOX injection. **F**, Total circulating leukocyte numbers. **G**, Numbers of circulating monocytes, neutrophils, T cells, and B cells (n=5–9 mice per group). Data in **D, F,** and **G** are shown as individual biological replicates with mean±SEM. Statistical significance in **D** was assessed using unpaired 2-tailed Student *t* tests. Statistical significance in **F** and **G** was assessed by 2-way ANOVA followed by uncorrected Fisher’s LSD multiple comparisons test. Exact *P* values are shown in the figure.

**Supplementary Figure 6.**
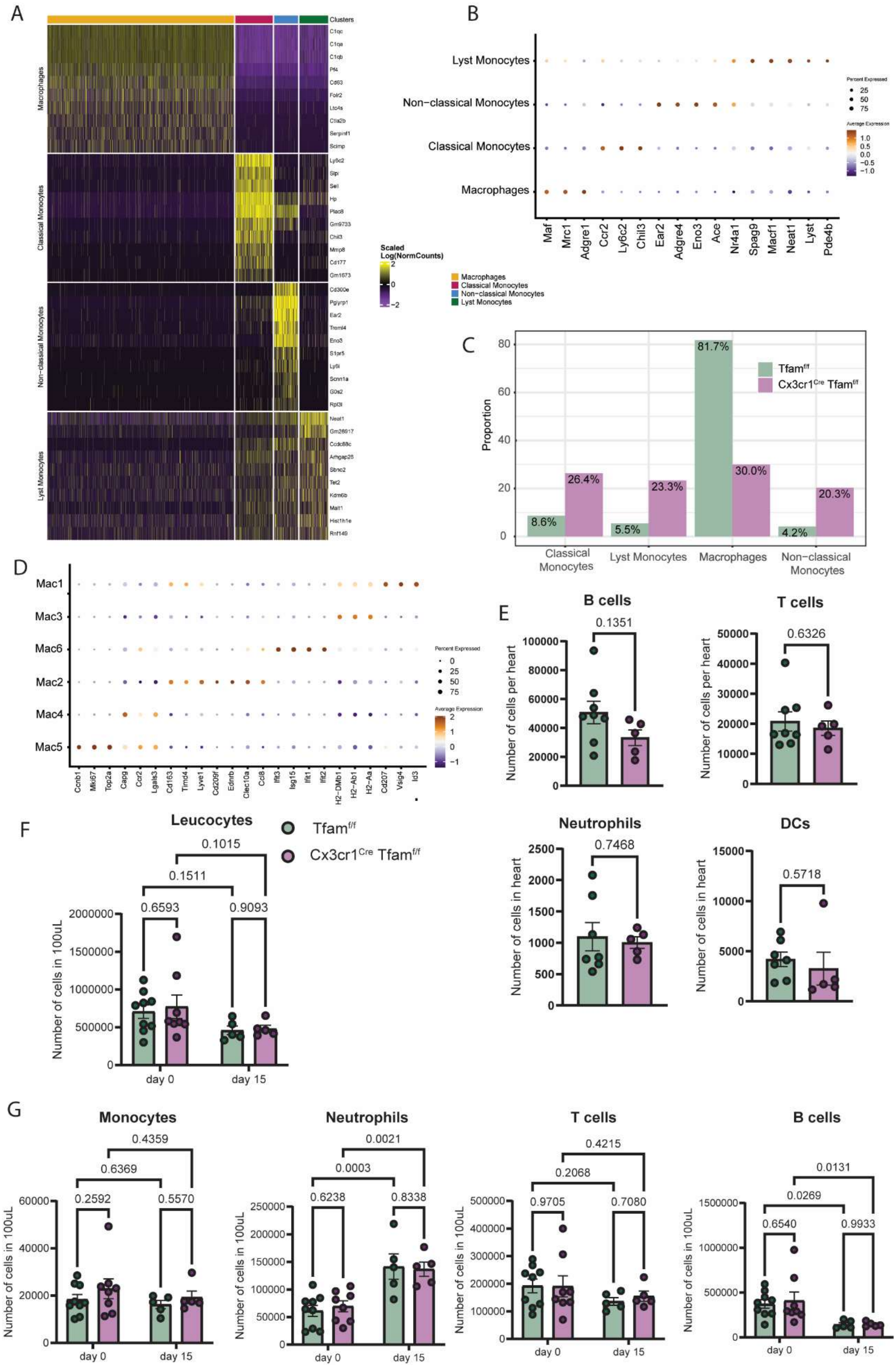
I*g*f1 expression in mouse cardiac macrophages and *IGF1* expression in human resident-like cardiac macrophages. **A**, Dot plot showing the 10 genes most strongly enriched in cardiac macrophages relative to other CD45⁺ cardiac immune populations in the steady-state mouse scRNA-seq dataset. Dot size indicates the percentage of cells expressing each gene, and color indicates scaled average expression within each immune population. *Igf1* is highlighted. **B**, Violin plots show the distribution of *Igf1* expression across mouse CD45⁺ cardiac immune populations under steady-state conditions. **C**, Dot plot showing selected marker genes used to annotate macrophage populations identified by reanalysis of the published human cardiac single-nucleus RNA-seq dataset. Dot size indicates the percentage of nuclei expressing each gene, and color indicates scaled average expression within each population. **D**, Violin plots showing the distribution of *IGF1* expression across total cardiac macrophages from control and DOX-exposed human samples.

**Supplementary Figure 7.**
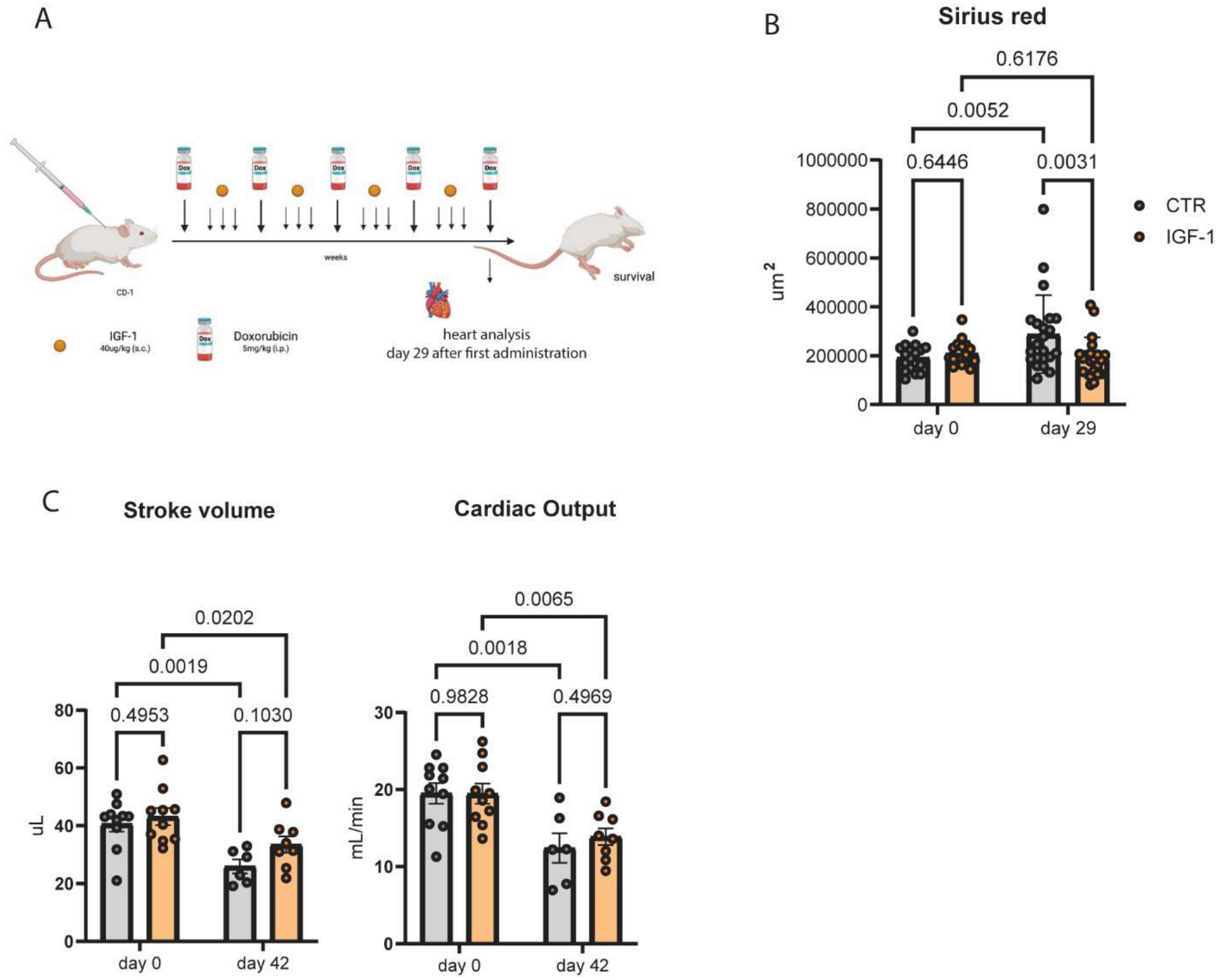
Histological and echocardiographic assessment of IGF-1–treated mice during doxorubicin administration. **A**, Schematic of the DOX and IGF-1 treatment protocol in wild-type CD1 mice. Mice received weekly intraperitoneal injections of DOX at 5 mg/kg for up to 5 weeks and subcutaneous injections of recombinant IGF-1 at 40 μg/kg 3 times per week. Survival was monitored throughout the study, and heart samples were collected 29 days after the first DOX injection. **B**, Myocardial fibrosis assessed by Sirius Red staining at baseline and 29 days after the first DOX injection in mice treated with vehicle control (CTR) or IGF-1. Fibrosis was quantified as Sirius Red-positive area (n=9–18 mice per group). **C**, Stroke volume and cardiac output mass measured by echocardiography at baseline and 42 days after the first DOX injection in mice treated with vehicle or IGF-1 (n=6–10 mice per group). Data in **B** and **C** are shown as individual biological replicates with mean±SEM. Statistical significance was assessed by 2-way ANOVA followed by uncorrected Fisher’s LSD multiple comparisons test. Exact *P* values are shown in the figure. CTR indicates vehicle control; DOX, doxorubicin; and IGF-1, insulin-like growth factor 1.

